# Multi-second cortical waves maintain hierarchical alignment across species and consciousness states with speed scaling allometrically

**DOI:** 10.64898/2026.12.18.775145

**Authors:** Yiyun Qi, Nan Yin, Qian Chen, Dante Picchioni, Ruoming Wang, Yameng Gu, Garth J. Thompson, Jeff H. Duyn, Zhifeng Liang, Zhiwei Ma

**Author notes:** Corresponding authors: Jeff H. Duyn, Zhifeng Liang, Zhiwei Ma. Yiyun Qi, Nan Yin, and Qian Chen contributed equally to this work.

## Abstract

Spontaneous brain activity in mammals shows widespread, multi-second fluctuations of unclear origin and role. In human fMRI and macaque electrocorticography (ECoG), these fluctuations can travel as waves along the cortical hierarchy. Whether such propagation generalizes across species and states of consciousness, and what determines its speed, remain unknown. Here, we applied lag mapping to 564 h of resting-state fMRI from 372 mice, rats, marmosets and humans during wakefulness and, in mice and humans, during sleep and anesthesia. In every species and state examined, propagation aligned with the cortical hierarchy, measured by principal functional connectivity gradients, with bottom-up more prevalent than top-down propagation during wakefulness. In simultaneous mouse ECoG–fMRI, multi-second gamma-band power propagation correlated most strongly with the fMRI-derived gradient. Estimated speed scaled allometrically with species-mean brain volume, rising tenfold over a 3,000-fold range while keeping awake cortical traversal time within ∼10–14 s across species. Speed also varied with state: human waves were slower in stage 2–3 non-rapid eye movement sleep than during wakefulness, whereas mouse waves were faster under dexmedetomidine anesthesia. Together, these findings reveal that multi-second waves maintain evolutionarily conserved hierarchical alignment, while their speed scales with brain size and shifts across states of consciousness.

## Introduction

Spontaneous cortical activity often unfolds as traveling waves that span distributed functional networks^1–3^. Such waves occur at multiple temporal scales, including electrophysiological oscillations with millisecond-to-second cycles across different frequency bands^4,5^. At slower timescales, multi-second propagation emerges in low-frequency (below 0.1 Hz; also termed infra-slow) blood oxygen level-dependent (BOLD) fluctuations, which traverse much of the cortex and track arousal changes^6,7^.

Previous functional network studies across mammalian species have identified the macroscale cortical hierarchy as a core organizing principle for these distributed networks^8–10^. In the human brain, this hierarchy aligns with the principal functional connectivity gradient (PG), whose axis spans from unimodal sensorimotor and visual cortices to transmodal association cortices such as the default mode network (DMN)^8^, whereas network ordering along the PG varies in other mammals^8–10^. Multi-second functional magnetic resonance imaging (fMRI) waves can propagate along this axis, linking the cortical hierarchy to dynamic, large-scale activity patterns^3,6,11^. To date, however, such hierarchy-aligned propagation has been characterized mainly in humans with fMRI and in macaques with electrocorticography (ECoG)^3,6,11^. Comparative fMRI studies have shown that recurring coactivation states are largely conserved across mice, macaques and humans^12^, and have described propagating activity in rats and humans^13,14^, but whether the lag structure of multi-second fMRI waves aligns with the cortical hierarchy across mammalian species within a common framework has not been systematically tested. This is a demanding test: from mice to humans, brain volume increases more than 3,000-fold and the cortex shifts from lissencephalic, sensorimotor-dominated sheets to a folded cortex with greatly expanded association networks^15^, changes that could reshape network layouts and specific wave routes even if alignment with the hierarchy is conserved.

Hierarchical alignment must also be tested across states of consciousness. Natural sleep stages reorganize multi-second propagation patterns in humans^16^, and propofol anesthesia alters electrophysiological phase waves in macaques^17^, but whether alignment with the cortical hierarchy endures through sleep and anesthesia, and in more than one species, remains unclear.

At the electrophysiological level, BOLD dynamics have been linked to infra-slow electrical activity^18,19^, and in standalone macaque ECoG, multi-second propagation along the cortical hierarchy was most prominent in gamma-band power^3^. Without simultaneous fMRI, however, it remains untested whether multi-second propagation of ECoG band-power envelopes aligns with the fMRI-derived PG in the same recordings, and whether this frequency specificity holds across wakefulness and natural sleep.

Whereas hierarchical alignment defines the spatial organization of multi-second fMRI waves, their propagation speed governs the timescale over which activity is coordinated across the cortex. Prior studies have examined diverse spatiotemporal properties of traveling waves, including spatial routes, lag topology, direction, phase and event duration^2,3,6,7,11,13,16^, but propagation speed has received less attention. Wave timing and direction carry behaviorally relevant information in electrophysiological recordings^5,20,21^, and sensory encoding and memory retrieval peak at different phases of the multi-second fMRI wave cycle^7^. Because larger brains span much greater cortical distances, comparing species tests two competing possibilities: if wave speed were invariant across species, cortical traversal time would lengthen in proportion to brain dimensions, whereas if speed scaled with linear brain dimensions (an exponent of 1/3 with respect to brain volume), traversal time would be preserved across brain sizes. Within a given brain, sleep changes arousal and propagation patterns^6,16^, while propofol-induced loss of consciousness alters functional coupling^22^, raising the parallel question of whether propagation speed is fixed by cortical anatomy or modulated by state of consciousness. Neither question has been systematically addressed across species.

To address these questions, we applied a common lag-mapping framework to resting-state fMRI from awake mice, rats, marmosets and humans, with additional analyses of sleep and anesthesia in mice and humans, using species- and state-specific PGs as our operational measure of the cortical hierarchy (Fig. 1). Principal propagation profiles, derived without reference to the PG, aligned with the corresponding PGs in every species and state of consciousness examined, with bottom-up propagation occupying more scan time than top-down propagation during wakefulness. In simultaneous mouse ECoG–fMRI, multi-second gamma-band power propagation showed the strongest positive correspondence with the fMRI-derived PG among the bands examined. Estimated wave speed scaled allometrically with species-mean brain volume, rising about tenfold across a more than 3,000-fold range and keeping awake cortical traversal time within ∼10–14 s across species, but did not vary detectably with brain volume within species. Wave speed also varied across states of consciousness, slowing during stage 2–3 non-rapid eye movement sleep in humans and increasing under dexmedetomidine anesthesia in mice. Together, these results show that alignment with the cortical hierarchy is a conserved feature of mammalian multi-second waves, whereas their propagation speed scales with brain size across species and varies with state of consciousness.

**Figure 1.**
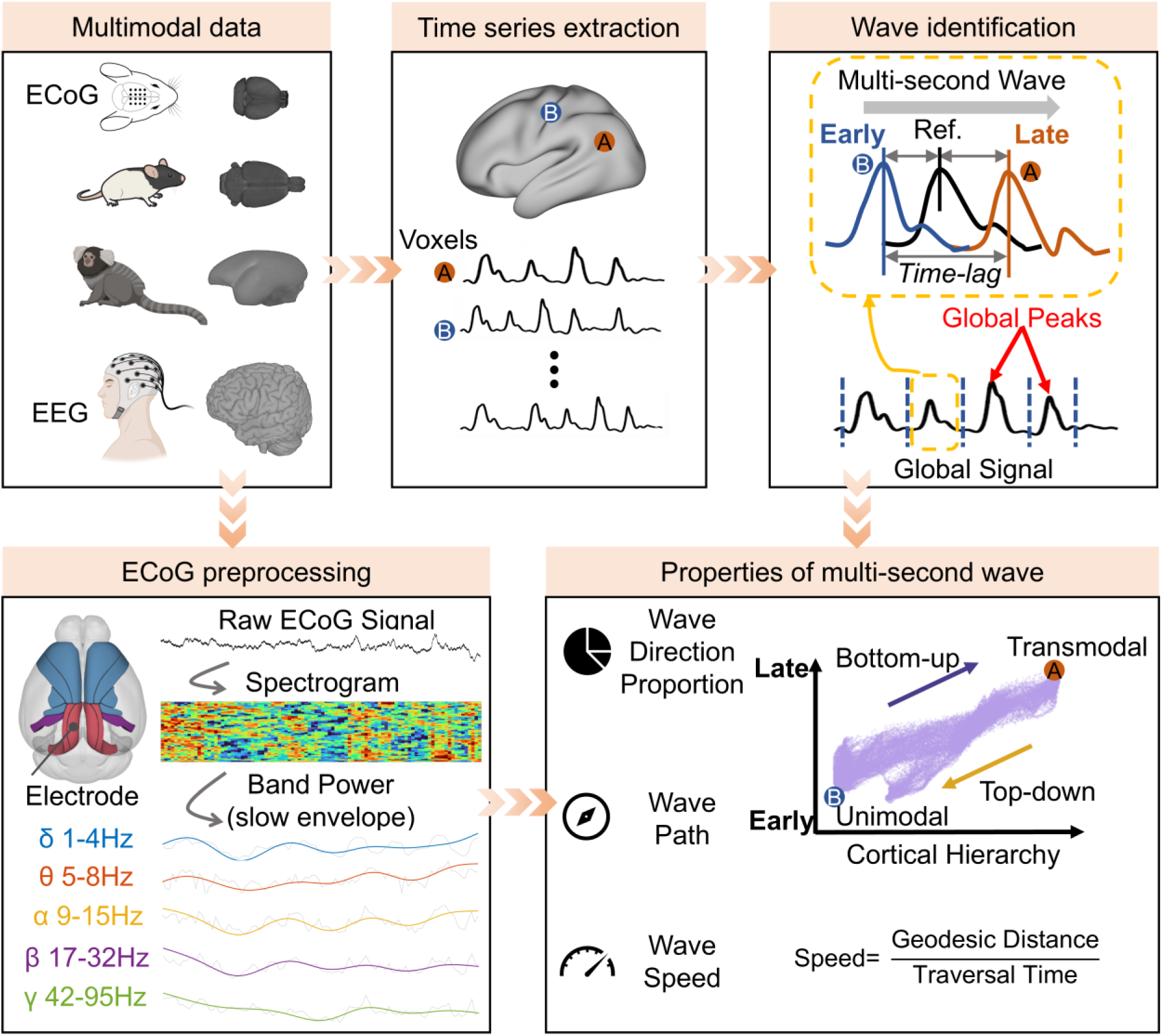
Schematic framework of multi-second cortical wave analysis. Resting-state fMRI data during wakefulness were analyzed across four species (mouse, rat, marmoset and human), together with sleep and anesthesia fMRI datasets in mice and humans; simultaneous electrophysiology–fMRI recordings included mouse cortical ECoG and human scalp EEG (Multimodal data, upper left). Preprocessed cortical time series were extracted across surface vertices or voxels, illustrated for example unimodal (B) and transmodal (A) cortical sites (Time series extraction, upper middle). Candidate events were defined between consecutive troughs (vertical dashed lines) of the cortical global signal around positive global peaks; within each event, local peak times (Early at B and Late at A) were referenced to the global signal peak to quantify relative time lags (upper right). In parallel, raw mouse ECoG signals were transformed via time–frequency spectrograms into slow band-power envelopes across five canonical frequency bands (*δ*, 1–4 Hz; *θ*, 5–8 Hz; *α*, 9–15 Hz; *β*, 17–32 Hz; *γ*, 42–95 Hz) for analogous lag-based propagation analysis (ECoG preprocessing, lower left). From propagation event lag maps, singular value decomposition (SVD) extracted the principal propagation profile (shown as wave path), illustrated along the canonical cortical hierarchy from unimodal site B to transmodal site A for a bottom-up event (whose early and late relative timing reverses during top-down propagation; lower right). Individual events were projected into 70 equal-sized PG bins and evaluated against a pooled null distribution to quantify directional temporal occupancy and wave speed, calculated as template cortical geodesic distance divided by traversal time. Created in BioRender. Ma, Z. (2026) https://BioRender.com/ytjh2uf. **Abbreviations:** Ref., reference time (global signal peak); SVD, singular value decomposition; PG, principal functional connectivity gradient.

## Results

### Multi-second fMRI waves in the awake state follow the cortical hierarchy across species

Principal fMRI propagation profiles, computed without reference to the PG, were spatially aligned with the corresponding PGs (our operational measure of cortical hierarchy)^8^ in awake mice, rats, marmosets and humans (Pearson r = 0.63, 0.82, 0.85 and 0.67; two-sided spin test, *p*_spin_ = 0.0002, 0.0002, 0.0017 and 0.0001, respectively; Fig. 2a; see *Methods* for polarity standardization and spin tests). This alignment was observed despite species-specific differences in network ordering and propagation trajectories (Fig. 2b). Spatial patterns were consistent in coronal sections and across both hemispheres (Figs. S1–S3), and spatial alignment remained significant after spatially regressing out residual motion-explained variance across all four awake species (all *p*_spin_ ≤ 0.0002; Figs. S4–S6).

**Figure 2.**
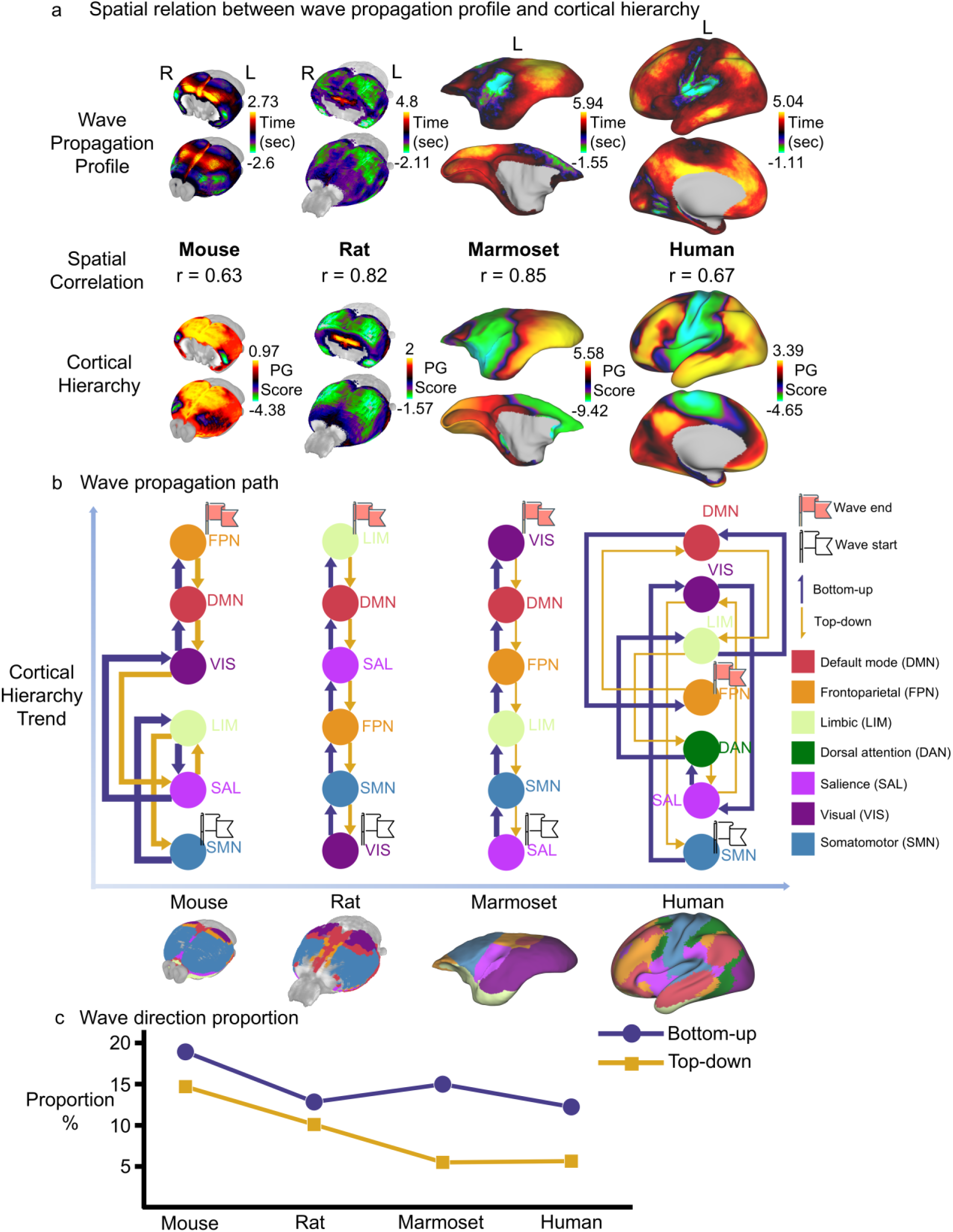
Multi-second fMRI waves follow the cortical hierarchy and favor bottom-up propagation during wakefulness. **(a)** Spatial alignment between the fMRI principal propagation profile (top row) and principal functional connectivity gradient (PG, bottom row) across awake mice, rats, marmosets and humans. Both maps were independently sign-adjusted with the somatomotor network (SMN) at the negative pole, and propagation profiles were centered on the SMN median. Pearson’s r here indicates spatial similarity between cortical hierarchy and propagation profile: mouse, r = 0.63, *p*_spin_ = 0.0002; rat, r = 0.82, *p*_spin_ = 0.0002; marmoset, r = 0.85, *p*_spin_ = 0.0017; human, r = 0.67, *p*_spin_ = 0.0001. **(b)** Network-level propagation trajectories. Functional networks are ordered along the vertical axis by mean PG value (low to high). Purple and yellow arrows denote bottom-up (toward higher PG) and top-down (toward lower PG) propagation, respectively; arrow and line width scales with temporal occupancy. White and pink flags mark wave start and end, respectively. **(c)** Temporal occupancy of bottom-up (purple) versus top-down (yellow) propagation across species (mean: mouse 18.96% vs. 14.67%; rat 12.78% vs. 10.00%; marmoset 14.97% vs. 5.33%; human 12.17% vs. 5.48%). Values are percentages of total scan duration, and do not sum to 100%; the remainder reflects time without significant hierarchy-aligned propagation. **Abbreviations:** PG, principal functional connectivity gradient; SMN, somatomotor network; LIM, limbic network; SAL, salience network; VIS, visual network; DMN, default mode network; FPN, frontoparietal network; DAN, dorsal attention network.

We next examined the sequence of recruitment across canonical functional networks along the corresponding PG. The PG broadly separated somatomotor cortex near its lower end from transmodal association networks (such as the DMN) near its upper end, although visual cortex occupied the upper extreme in awake marmosets (Fig. 2b). Across this axis, propagation followed species-specific routes, with both bottom-up (propagating toward higher PG values) and top-down (propagating toward lower PG values) events present in all four species (Fig. 2b; Fig. S7). During wakefulness, bottom-up propagation occupied more scan time than top-down propagation in all four species (18.96% versus 14.67% in mice, 12.78% versus 10.00% in rats, 14.97% versus 5.33% in marmosets and 12.17% versus 5.48% in humans; Fig. 2c). Hierarchy-aligned propagation therefore occupied 18–34% of scan time, whereas the remaining 66–82% did not meet the criteria for hierarchy-aligned propagation.

### Hierarchical wave propagation persists across states of consciousness

Having established that propagation aligned with the cortical hierarchy in the awake state, we next tested whether this alignment persisted during sleep and anesthesia by comparing principal fMRI propagation profiles with the corresponding state-specific PGs in mice and humans. In mice, the analysis included wakefulness, non-rapid eye movement (NREM) sleep, rapid eye movement (REM) sleep and dexmedetomidine anesthesia (Fig. 3a). With consistent polarity standardization, mouse fMRI propagation profiles remained positively correlated with the state-specific PG in every state (Pearson r = 0.63 during wakefulness, 0.82 during NREM, 0.58 during REM and 0.80 during dexmedetomidine anesthesia; two-sided spin test, *p*_spin_ = 0.0002, 0.0002, 0.0008 and 0.0002, respectively; Fig. 3a, f).

**Figure 3.**
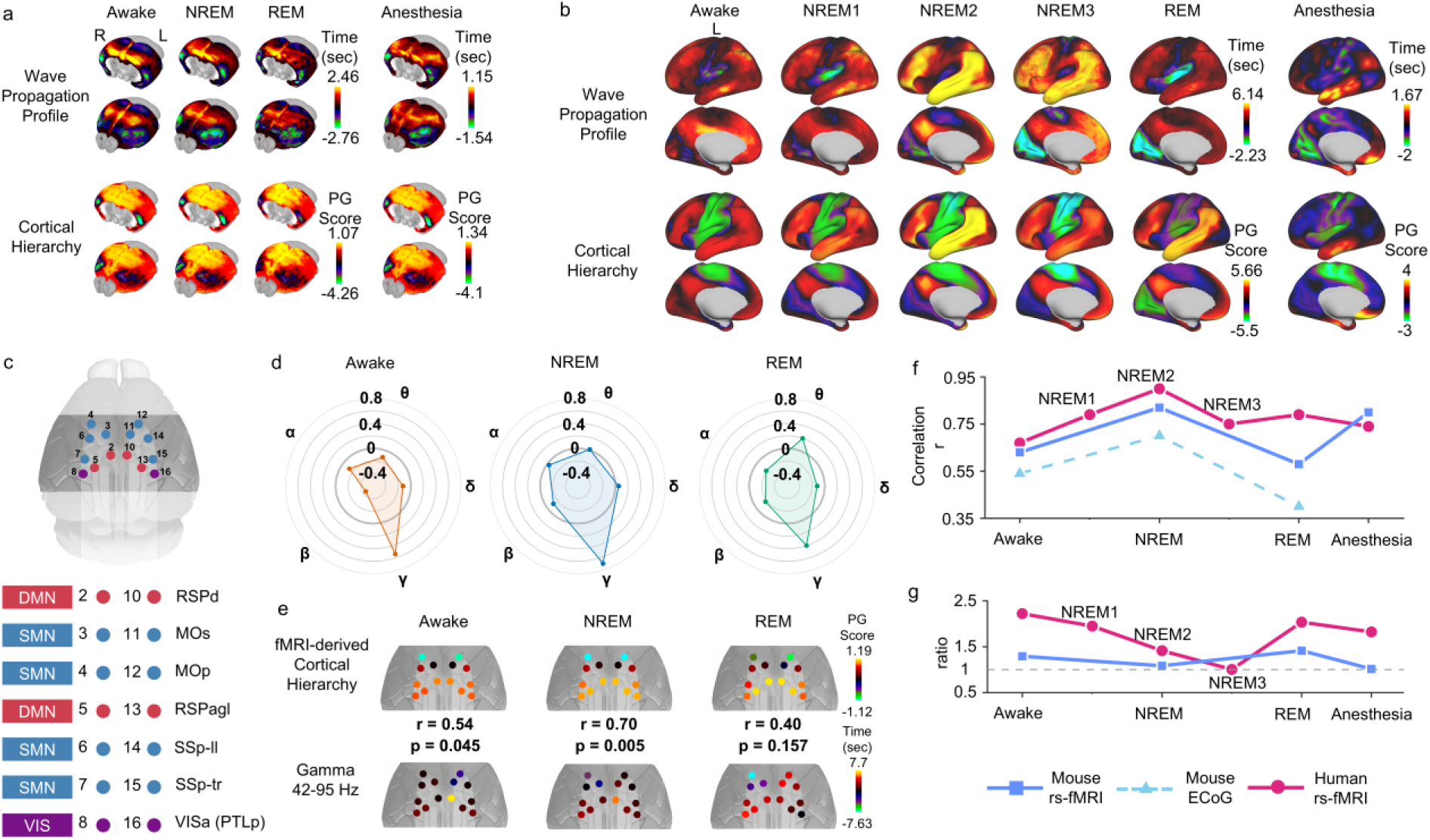
Multi-second wave propagation persists across states of consciousness and corresponds with gamma-band ECoG activity. **(a)** Mouse fMRI principal propagation profiles (top) and principal functional connectivity gradients (PGs, bottom) across wakefulness, NREM sleep, REM sleep and dexmedetomidine anesthesia. Both maps were sign-adjusted with the SMN at the negative pole, and propagation profiles were centered on the SMN median. **(b)** Human fMRI principal propagation profiles (top) and PGs (bottom) across wakefulness, NREM1–NREM3, REM sleep and propofol anesthesia, polarity-standardized and SMN-centered as in (a). **(c)** Cortical locations of 14 simultaneously recorded mouse ECoG electrodes mapped to the DMN (red), SMN (blue) and VIS (purple). **(d)** Radar plots of spatial correlation (Pearson’s *r*) between the fMRI-derived PG and ECoG band-power propagation profiles (delta, 1–4 Hz; theta, 5–8 Hz; alpha, 9–15 Hz; beta, 17–32 Hz; gamma, 42–95 Hz) during mouse wakefulness, NREM and REM sleep. **(e)** fMRI-derived PG (top) and gamma-band ECoG propagation profiles (bottom; SMN-referenced as in a) across electrode sites during wakefulness, NREM and REM sleep. **(f)** Spatial similarity (Pearson’s *r* after polarity standardization) between principal propagation profiles and corresponding fMRI-derived PGs across states for mouse resting-state fMRI (squares: wakefulness, 0.63, *p*_spin_ = 0.0002; NREM, 0.82, *p*_spin_ = 0.0002; REM, 0.58, *p*_spin_ = 0.0008; anesthesia, 0.80, *p*_spin_ = 0.0002), mouse gamma-band ECoG (triangles: wakefulness 0.54, NREM 0.70, REM 0.40) and human resting-state fMRI (circles: wakefulness 0.67, NREM1 0.79, NREM2 0.90, NREM3 0.75, REM 0.79, anesthesia 0.74; all six states *p*_spin_ = 0.0001; two-sided spin tests). **(g)** Bottom-up-to-top-down fMRI temporal occupancy ratio across states in humans (circles: NREM1–NREM3) and mice (squares: NREM); the dashed line at 1.0 indicates parity. **Abbreviations:** PG, principal functional connectivity gradient; NREM, non-rapid eye movement; REM, rapid eye movement; SMN, somatomotor network; DMN, default mode network; VIS, visual network; RSPd, dorsal retrosplenial area; MOs, secondary motor area; MOp, primary motor area; RSPagl, lateral agranular retrosplenial area; SSp-ll, primary somatosensory area, lower limb; SSp-tr, primary somatosensory area, trunk; VISa, anterior visual area; PTLp, posterior parietal association area.

In humans, hierarchical alignment similarly persisted across wakefulness, NREM stages 1–3, REM sleep and propofol anesthesia (Pearson r = 0.67 during wakefulness, 0.79 during NREM1, 0.90 during NREM2, 0.75 during NREM3, 0.79 during REM and 0.74 during propofol anesthesia; two-sided spin test, *p*_spin_ = 0.0001 for all six states; Fig. 3b, f). Spatially regressing out residual motion-explained variance left the spatial patterns largely unchanged, and spatial alignment remained significant across all states in both species (all *p*_spin_ ≤ 0.0008; Figs. S4 and S5).

At the network level, unimodal (somatomotor or visual) and transmodal association networks remained at opposite ends of the propagation trajectory, although intermediate network rankings and recruitment order varied by state of consciousness (Figs. S8 and S9; see Fig. S10a for regional deviations from the PG–propagation relationship). Consistent with the awake state, the bottom-up-to-top-down occupancy ratio remained above 1 in both species across states, but approached parity during human NREM3 (ratio = 1.005), mouse NREM (1.086) and mouse dexmedetomidine anesthesia (1.016). Ratios increased again during REM sleep and remained above 1 under propofol anesthesia (Fig. 3g). Thus, state of consciousness altered intermediate network recruitment and directional balance without reversing the overall alignment with the cortical hierarchy.

### Gamma-band ECoG power propagation shows the strongest positive correspondence with the fMRI-derived PG

To test whether hierarchy-aligned propagation has a frequency-specific electrophysiological signature across states of consciousness, we analyzed multi-second propagation of ECoG band-power envelopes in simultaneous mouse ECoG–fMRI recordings across 14 electrodes spanning the DMN, somatomotor and visual networks (Fig. 3c). When ECoG propagation profiles were compared with the fMRI-derived PG, our measure of the cortical hierarchy, at the 14 electrode regions of interest, delta (1–4 Hz), theta (5–8 Hz), alpha (9–15 Hz) and beta (17–32 Hz) profiles showed weaker or negative correlations across states (Fig. 3d; Fig. S11). In contrast, the gamma band consistently exhibited the strongest positive correspondence with the fMRI-derived PG in each state (Fig. 3d), consistent with prior standalone macaque ECoG findings^3^.

We therefore examined gamma-band (42–95 Hz) power propagation profiles at the electrode locations (Fig. 3e). The gamma profile correlated positively with the fMRI-derived PG during wakefulness (Pearson r = 0.54) and NREM sleep (r = 0.70), whereas the correlation during REM sleep was not statistically significant (r = 0.40, p = 0.157) (Fig. 3e, f). The gamma band retained the strongest positive correspondence with the PG when channels with missing data were excluded rather than interpolated, although the REM correlation was lower (r = 0.19; Fig. S12).

### Multi-second wave speed scales allometrically with brain volume across species

Whereas alignment with the cortical hierarchy was conserved across species and states, estimated propagation speed varied markedly with brain size. Across the four species in the awake state, species-level mean brain volume ranged from 0.36 mL in mice to 1,172.39 mL in humans (a more than 3,000-fold range), while estimated multi-second wave speed ranged from 1.10 to 10.87 mm/s, an approximately tenfold difference (Fig. 4a). A four-species ordinary least squares (OLS) model fitted to the species means in natural-log space showed a positive linear association, indicating that estimated wave speed scaled as a power law (allometrically) of species-mean brain volume (slope = 0.29, 95% confidence interval [CI] 0.20–0.39; *R*^2^ = 0.99, adjusted *R*^2^ = 0.98; two-sided p = 0.006). The 95% CI included 1/3, the exponent expected if speed scaled with linear brain dimensions. All leave-one-species-out refits retained positive power-law slopes (0.25 to 0.32), with a mean *R*^2^ of 0.98 (range, 0.92 to 0.998). The lowest *R*^2^ (0.92) occurred when the human observation was omitted.

**Figure 4.**
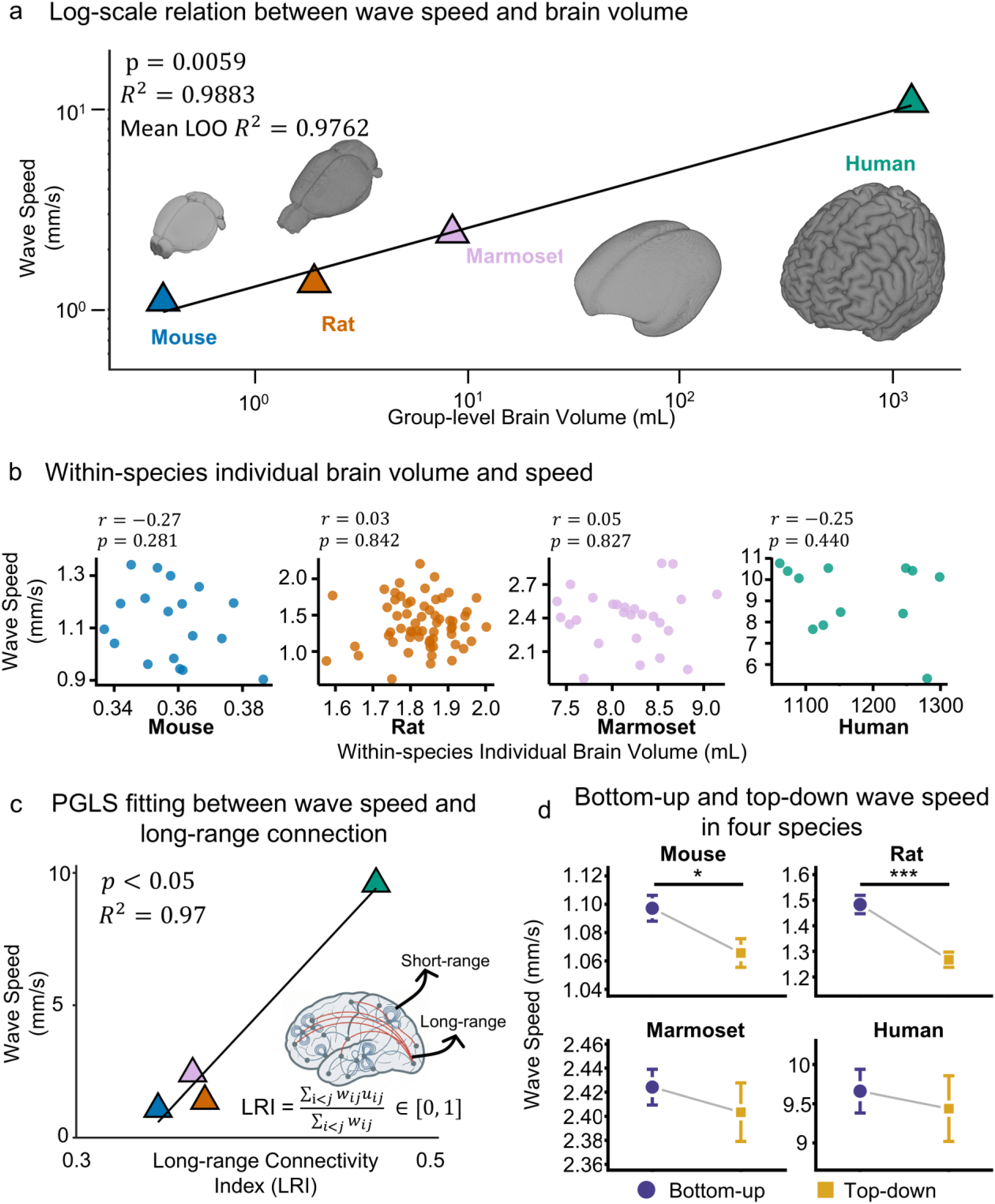
Multi-second wave speed scales allometrically with brain volume across species and is associated with long-range functional connectivity. **(a)** Ordinary least-squares (OLS) association between species-mean natural-log multi-second wave speed and species-mean natural-log brain volume across awake species (*n* = 4). Points on logarithmic axes show species geometric means (brain volume, wave speed): mouse, 0.36 mL, 1.10 mm/s; rat, 1.83 mL, 1.36 mm/s; marmoset, 8.16 mL, 2.41 mm/s; human, 1,172.39 mL, 10.87 mm/s. The four-species OLS model yielded slope = 0.29 (95% confidence interval (CI) 0.20–0.39), *R*^2^ = 0.99, adjusted *R*^2^ = 0.98 and *p* = 0.006 (four leave-one-species-out refits: mean *R*^2^ = 0.98, range 0.92–0.998). **(b)** Within-species associations between individual brain volume and multi-second wave speed. Each point represents one awake individual. No significant correlation is observed at the within-species individual level (all p > 0.05): mouse, r = −0.269, p = 0.281; rat, r = 0.026, p = 0.842; marmoset, r = 0.045, p = 0.827; human, r = −0.247, p = 0.440. **(c)** Phylogenetic generalized least squares (PGLS) association between untransformed pooled awake event speed and the long-range connectivity index (LRI). In mouse, rat, marmoset and human, speeds were 1.08, 1.39, 2.42 and 9.59 mm/s, and LRI values were 0.3451, 0.3710, 0.3643 and 0.4654, respectively. The four-species model yielded slope = 73.47 (95% CI 31.33–115.61), *R*^2^ = 0.97, adjusted *R*^2^ = 0.95, two-sided *p* = 0.02 and Pagel’s *λ* = 10^−6^. **(d)** Awake propagation speed of bottom-up (BU, circles) and top-down (TD, squares) multi-second waves, connected by lines within each species: mouse (mean ± s.e.m., mm/s, across events, BU: 1.10 ± 0.01, TD: 1.07 ± 0.01), rat (BU: 1.48 ± 0.04, TD: 1.27 ± 0.03), marmoset (BU: 2.42 ± 0.01, TD: 2.40 ± 0.02) and human (BU: 9.66 ± 0.28, TD: 9.44 ± 0.42). Directional differences were evaluated using two-sided Welch’s *t*-tests (\**p* < 0.05; \*\*\**p* < 0.001). **Abbreviations:** OLS, ordinary least squares; LOO, leave-one-out; CI, confidence interval; PGLS, phylogenetic generalized least squares; LRI, long-range connectivity index; BU, bottom-up; TD, top-down.

Within each primary awake dataset, brain volume was not significantly associated with multi-second wave speed (two-sided Pearson tests: mouse, r = −0.269, p = 0.281, n = 18; rat, r = 0.026, p = 0.842, n = 63; marmoset, r = 0.045, p = 0.827, n = 26; human, r = −0.247, p = 0.440, n = 12; Fig. 4b). These tests had limited sensitivity, however, because within-species brain volumes spanned a narrow range and speed was computed with a single species-level template geodesic distance. To account for acquisition and preprocessing factors across seven awake cohorts spanning all four species (derived from 1,215 awake runs), a linear mixed-effects model partitioned individual-level natural-log brain volume into species-mean values and within-species individual deviations, with individual-level natural-log wave speed as the dependent variable (Table 1). The species-mean term was positively associated with wave speed (β = 0.27 ± 0.04 s.e., t = 7.39, p = 0.009), whereas the within-species individual-deviation estimate was positive but did not reach the 0.05 significance threshold (β = 0.17 ± 0.09 s.e., p = 0.0502). None of the tested acquisition or preprocessing covariates were significant.

**Table 1.** Linear mixed-effects model of multi-second wave propagation speed. The model predicted multi-second wave speed from the species mean of brain volume and each observation’s deviation from its species mean, together with acquisition and preprocessing covariates, with species included as a random intercept. The analysis comprised 1,215 awake runs across four species and seven cohorts: 30 runs from Dataset 1; 65 runs from Dataset 3; 363 runs from Dataset 4; 24 runs from Dataset 5; 17 runs from Dataset 6; 33 runs from Dataset 7; and 683 runs from Dataset 8. Two-sided *p* values were obtained from *t*-tests using Satterthwaite-approximated degrees of freedom; \**p* < 0.05.

| **Fixed Effects** | **Estimate (β)** | **SE** | **t-value** | **p-value** |
|---|---|---|---|---|
| **Main Predictors** |  |  |  |  |
| Species-Mean Brain Volume | **0.27** | 0.04 | 7.39 | **0.0092\*** |
| Within-species Individual Brain Volume Deviation | 0.17 | 0.09 | 1.96 | 0.0502 |
| **Confounders (Covariates)** |  |  |  |  |
| Voxel Volume (mm<sup>3</sup>) | 0.01 | 0.01 | 1.45 | 0.1487 |
| Repetition Time (TR) | -0.06 | 0.07 | -0.89 | 0.4724 |
| Distortion Correction (Yes vs. No) | 0.13 | 0.15 | 0.90 | 0.4435 |
| Physiological Noise Regression (RETROICOR) | -0.03 | 0.07 | -0.47 | 0.6402 |
| Tissue Regression (WM/CSF/GS) | 0.10 | 0.11 | 0.90 | 0.4049 |
| Processing Space (Volume vs. Surface) | -0.01 | 0.02 | -0.26 | 0.7925 |
| **Random Effects** | **Variance** |  | **Std. Dev.** |  |
| Species (Intercept) | 0.029 |  | 0.171 |  |
| Residual | 0.033 |  | 0.182 |  |

**Abbreviations:** SE, standard error; TR, repetition time; WM, white matter; CSF, cerebrospinal fluid; GS, global signal.

Beyond overall brain volume, we tested whether wave speed also covaried with how strongly functional connectivity is weighted toward long distances, indexed by the long-range connectivity index (LRI; the connectivity-weighted mean rank of geodesic distance; Methods). LRI was 0.3451 in mice, 0.3710 in rats, 0.3643 in marmosets and 0.4654 in humans. A four-species phylogenetic generalized least squares (PGLS) analysis^23,24^ showed a positive association between wave speed and LRI (slope = 73.47, 95% CI 31.33–115.61; *R*^2^ = 0.97, adjusted *R*^2^ = 0.95, two-sided p = 0.02; Fig. 4c). The maximum-likelihood estimate of Pagel’s λ reached the numerical lower bound of 10^−6^ (equivalent to OLS and not reliably estimable from four species). Because the human observation lay above the three tightly clustered nonhuman species in both wave speed and LRI, this fitted relationship mainly separated humans from the sampled nonhuman species.

We also tested whether propagation speed differed between bottom-up and top-down multi-second waves within each species during wakefulness (Fig. 4d). Bottom-up waves propagated faster than top-down waves in mice (mean ± s.e.m.: 1.10 ± 0.01 versus 1.07 ± 0.01 mm/s, p < 0.05) and rats (1.48 ± 0.04 versus 1.27 ± 0.03 mm/s, p < 0.001), whereas no significant directional difference was detected in marmosets (2.42 ± 0.01 versus 2.40 ± 0.02 mm/s) or humans (9.66 ± 0.28 versus 9.44 ± 0.42 mm/s). These within-species directional differences in rodents were small relative to the tenfold cross-species differences in wave speed.

### Wave speed varies across states of consciousness in humans and mice

We next used event-level linear mixed-effects models to compare multi-second wave speed in each state of consciousness with wakefulness in mice and humans (two-sided Satterthwaite t-tests; Fig. 5). In the mouse wakefulness and sleep cohort (Fig. 5a), wave speed did not differ significantly from wakefulness during NREM sleep (95% CI: [−0.02, 0.03], p = 0.710) or REM sleep (95% CI: [−0.04, 0.10], p = 0.426). By contrast, wave speed was significantly higher under dexmedetomidine anesthesia than during wakefulness (speed difference = 1.53 mm/s, 95% CI: [1.38, 1.68], p < 0.001; Fig. 5a).

**Figure 5.**
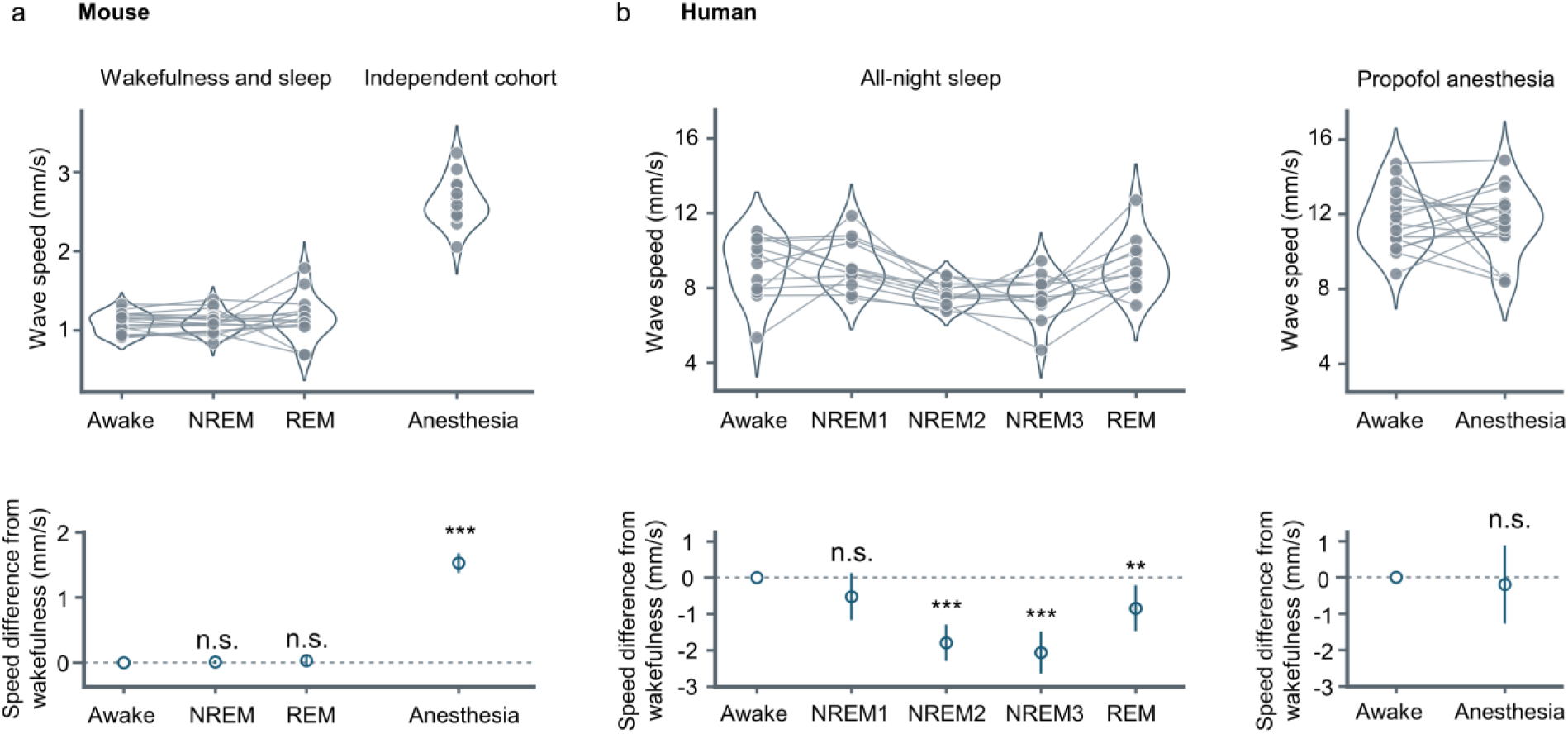
Multi-second wave propagation speeds across states of consciousness in mice and humans. For each upper panel, each filled circle represents an individual-level mean speed in each state. Violin widths show the distribution of these means, and lines connect observations from the same individual across states. Three mice and one human participant lack REM sleep data points because they did not enter this stage during recording. For each lower panel, open circles show LME-estimated differences in wave speed from wakefulness. The awake circle marks the fixed zero reference on the horizontal dashed line, and vertical bars show 95% confidence intervals. Separate event-level linear mixed-effects (LME) models were fitted for mice, human sleep and human propofol anesthesia, treating state of consciousness as a fixed effect, with individual identity and scanning sessions nested within individuals as random intercepts (two-sided Satterthwaite t-tests; \**p* < 0.05, \*\**p* < 0.01, \*\*\**p* < 0.001; n.s., not significant, *p* > 0.05). **(a)** Wave speed (top) and speed difference from wakefulness (bottom) across Awake, NREM, REM (Dataset 1) and Anesthesia in mice. The unconnected points under Anesthesia represent mice from an independent cohort studied under dexmedetomidine anesthesia (Dataset 2). **(b)** Wave speed (top) and speed difference from wakefulness (bottom) across Awake, NREM1–3 and REM (left) and across Awake and propofol anesthesia (right) in humans. The all-night sleep cohort (Dataset 5) and the propofol cohort (Dataset 6) each provided its own awake reference. **Abbreviations:** NREM, non-rapid eye movement; REM, rapid eye movement; LME, linear mixed-effects; n.s., not significant.

In the human all-night sleep cohort, compared with wakefulness, wave speed did not differ significantly during NREM1 (95% CI: [−1.17, 0.12], p = 0.114), but was significantly lower in NREM2 (speed difference = −1.80 mm/s, 95% CI: [−2.30, −1.30], p < 0.001), NREM3 (speed difference = −2.06 mm/s, 95% CI: [−2.64, −1.48], p < 0.001) and REM sleep (speed difference = −0.84 mm/s, 95% CI: [−1.47, −0.21], p < 0.01; Fig. 5b). In the separate human anesthesia cohort, wave speed under deep propofol anesthesia did not differ significantly from wakefulness (95% CI: [−1.27, 0.88], p = 0.705; Fig. 5b). Thus, multi-second wave speed changed across sleep stages in humans but not in mice, and was higher under mouse dexmedetomidine anesthesia, without changing significantly under human propofol anesthesia.

### Narrowly bounded cortical traversal time accounts for allometric wave-speed scaling across species

Because propagation speed is determined by cortical geodesic distance divided by traversal time, we finally examined whether the tenfold cross-species speed scaling (Fig. 4a) arose from shortened traversal times or from crossing vastly larger cortices within a similar temporal window. Consistent with the speed–volume exponent near 1/3, mean awake cortical traversal times remained within ∼10–14 s across mice (11.74 s), rats (14.14 s), marmosets (12.16 s) and humans (10.13 s) despite modest interspecies differences (Welch’s one-way ANOVA, *p* < 0.001). Observed traversal time therefore varied minimally with brain volume (log–log slope = −0.029), in contrast to the steep theoretical increase expected if all species were fixed at mouse speed (slope = 0.262; Fig. 6a).

**Figure 6.**
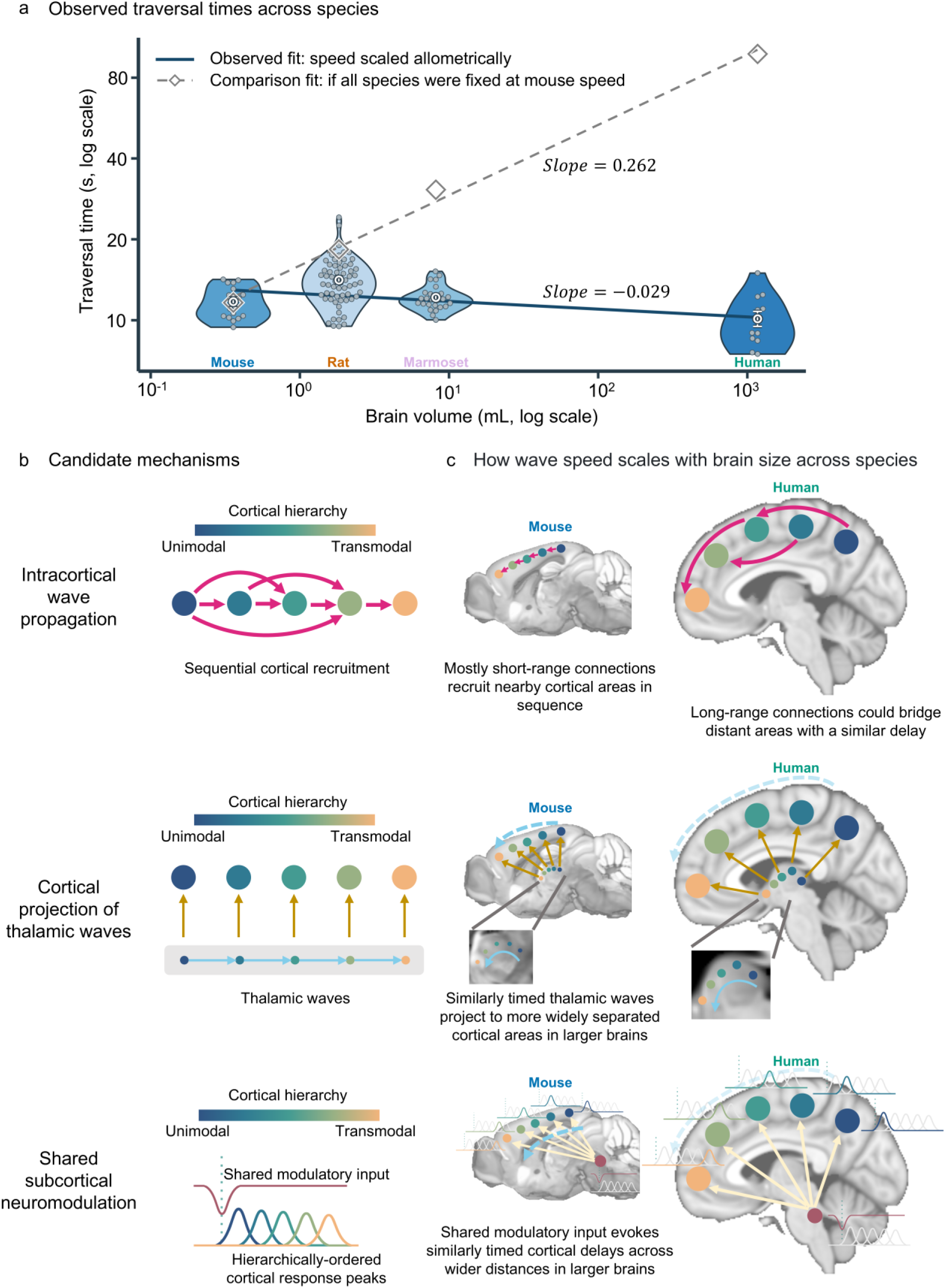
Multi-second wave traversal times across species and candidate mechanisms for allometrically scaled wave speed. (a) Observed and theoretical comparison traversal times across species during wakefulness on logarithmic axes. Each dot shows one individual’s wave traversal time. Violin blue intensities follow a rank-ordered color scale from shorter (darker) to longer (lighter) species-specific mean traversal time. White circles indicate means and vertical bars show ±1 s.e.m. Cross-species differences were tested using Welch’s one-way ANOVA followed by six Holm-corrected two-sided Welch’s *t*-tests. The solid line shows the equally weighted ordinary least-squares (OLS) log–log linear fit to the species-specific mean traversal times and brain volumes (slope = −0.029). Open diamonds show theoretical comparison traversal times computed by dividing each species’ template geodesic distance by the mouse multi-second wave speed, with the dashed line showing the corresponding OLS log–log fit (slope = 0.262). **(b)** Three candidate mechanisms for multi-second cortical wave propagation along the cortical hierarchy (node colors span unimodal to transmodal cortex). Mechanism 1 (top): intracortical wave propagation via corticocortical connections (magenta arrows); Mechanism 2 (middle): cortical projection (gold arrows) of a thalamic wave (cyan arrows); Mechanism 3 (bottom): hierarchically ordered cortical response peaks evoked by a shared subcortical neuromodulatory input (for example, from the locus coeruleus or nucleus basalis of the basal forebrain), where a transient fluctuation in the shared input (brown curve, with the vertical dashed line marking input timing) evokes regional cortical response curves (colored traces) that peak at progressively longer lags from unimodal to transmodal cortex. **(c)** The rationale for how each mechanism explains allometrically scaled wave speed. Mechanism 1 (top): long-range corticocortical connections in humans (right), compared with predominantly short-range connections in mice (left), could bridge distant areas with similar delays; Mechanism 2 (middle): similarly timed thalamic waves (insets) project to more widely separated cortical targets in larger brains; Mechanism 3 (bottom): widespread neuromodulatory projections (pale yellow arrows) evoke similarly timed cortical response delays across wider cortical distances in larger brains. Dashed cyan arcs in the middle and bottom rows indicate the resulting apparent cortical wave propagation. **Abbreviations:** ANOVA, analysis of variance; OLS, ordinary least squares.

## Discussion

Across four mammalian species spanning a more than 3,000-fold range in brain volume, multi-second fMRI waves aligned with the cortical hierarchy (indexed by each species’ PG), with bottom-up propagation predominating during wakefulness. In mice and humans, alignment with state-specific PGs persisted through sleep and anesthesia, even as intermediate network order and directional balance shifted. In simultaneous mouse ECoG–fMRI recordings, gamma-band power propagation showed the strongest positive correspondence with the fMRI-derived PG. Estimated wave propagation speed, by contrast, scaled allometrically with species-mean brain volume, keeping awake cortical traversal time within ∼10–14 s across species, and varied with state of consciousness. Together, across two rodents and two primates spanning lissencephalic to folded cortices, these comparisons separate a conserved hierarchical axis of multi-second propagation from size- and state-dependent wave speed.

### Hierarchical alignment persists despite distinct routes

Across awake mice, rats, marmosets and humans, principal propagation profiles, computed without reference to the PG, aligned with each species’ PG. This alignment held even though the PG itself differed across species: in humans it spans unimodal to transmodal cortex^8^, whereas in marmosets it separates sensorimotor from visual cortex, with the unimodal-to-transmodal axis emerging as the second gradient^9^, consistent with visual cortex occupying the upper extreme of the awake marmoset PG in our data. In mice and humans, propagation profiles likewise tracked state-specific PGs across sleep and anesthesia even as intermediate network rankings shifted. What is conserved is therefore alignment with each species’ and state’s PG, the dominant axis of functional connectivity, rather than an identical network ordering or propagation route. Anatomical organization provides plausible constraints on this relationship: in humans, structural connectivity aligns more closely with functional patterns in unimodal than in transmodal cortex^25,26^ and slow eigenmodes tether structure and function more strongly in unimodal regions^27^. In marmosets, tracer-based structural gradients closely reproduce the functional gradients^9^. Because both the propagation profile and the PG were estimated from the same recordings, the PG may also partly reflect the propagating dynamics themselves rather than static connectivity alone^3^. Our lag-based analysis complements the conserved coactivation states reported across mice, macaques and humans^12^ by showing that the temporal ordering of multi-second activity also follows each species’ PG. Yet propagation also has directional and regional features that a static, undirected gradient does not capture. During wakefulness, propagation toward higher PG values (termed bottom-up) occupied more scan time than the reverse in all four species. Where the PG tracks the unimodal-to-transmodal hierarchy, as in humans, this asymmetry motivates hypotheses about feedforward and feedback processing^4^, although lag analysis measures relative timing rather than directed information transfer. Hierarchy-aligned waves occupied only 18–34% of awake scan time; the remaining 66–82% did not meet the detection criteria and may reflect non-propagating fluctuations, local dynamics or propagation along secondary axes not characterized here. Deviation maps also showed that the visual network, anterior cingulate cortex and parts of the somatomotor network departed most from the linear PG–lag relationship across states of consciousness (Fig. S10a). These deviations may reflect altered local coupling or subcortical input that a single macroscale axis does not capture.

### Alignment persists across sleep and anesthesia while directional balance shifts

Sleep and anesthesia preserved the alignment of multi-second fMRI propagation with each state’s PG. In both mice and humans, fMRI propagation–PG correlations remained high in every state examined (r = 0.58–0.90; Fig. 3f), with unimodal and transmodal cortices remaining at opposite poles. Because this alignment held across deep NREM sleep and anesthesia, the macroscale propagation axis appears to reflect enduring circuit constraints rather than wakefulness-dependent processing.

What changed across states was the balance between bottom-up and top-down propagation along this axis. The awake bottom-up predominance weakened progressively with deepening human NREM sleep and approached parity in NREM3, a pattern mirrored in mouse NREM sleep (Fig. 3g). During REM sleep, associated with vivid internal experience in humans^28^, bottom-up predominance rebounded in both species, converging with a previous human fMRI analysis of sensory-to-higher-order propagation during REM^16^. Under anesthesia, the bottom-up-to-top-down ratio approached parity with dexmedetomidine in mice but remained above 1 with propofol in humans, a contrast in which agent and species are confounded. Across these group-level comparisons, directional balance shifted between bottom-up predominance and parity, rather than toward net top-down propagation.

These directional shifts parallel the distinct physiology of each state. Electrophysiological NREM slow waves preferentially engage frontal, cingulate and insular regions^29^, an organization that could contribute to the shift of multi-second BOLD propagation toward directional parity. REM sleep is accompanied by early activation of the pons, thalamus and visual cortex^16^, an ascending drive that could favor propagation from sensory toward higher-order cortex. Anesthetics engage arousal-regulating circuits through mechanisms that differ from sleep and from each other^30,31^. Propofol-induced loss of consciousness, for example, reduces connectivity within and between higher-order frontoparietal networks^22^, whereas intermediate network ordering and specific leading or lagging networks under anesthesia varied with agent and species (Figs. S8 and S9), including shifts involving arousal-related cingulate regions^32^. Sleep and anesthesia thus altered the directional balance and network recruitment order of multi-second waves, while preserving alignment with the cortical hierarchy.

### Gamma-band power propagation shows the strongest positive correspondence with the fMRI-derived PG

Simultaneous mouse ECoG–fMRI extends prior standalone macaque electrophysiology^3^ by relating band-power propagation to the fMRI-derived PG measured in the same recordings. Among the bands examined, gamma-band power propagation aligned positively with the PG during wakefulness and NREM sleep, whereas delta through beta bands showed weaker or negative correspondence (Fig. 3d–f; Fig. S11). This pattern accords with links between BOLD fluctuations and infra-slow electrical activity^18,19^ and, because gamma-band power indexes local population activity, aligns with the view that multi-second waves reflect slow fluctuations in cortical excitability along this axis^3^.

This correspondence nonetheless has clear limits. During REM sleep, the gamma–PG correlation was not statistically significant and, unlike in wakefulness and NREM sleep, dropped further when channels with missing data were excluded rather than interpolated (Fig. S12). In lower-frequency bands, divergence between ECoG and fMRI propagation was largest at retrosplenial, somatosensory, visual and posterior parietal sites, particularly during NREM sleep (Fig. S10b), identifying where electrophysiological and hemodynamic timing differ most. Because our analysis sampled 14 electrodes across seven cortical regions bilaterally and compared band-power propagation profiles rather than oscillatory phase or event-by-event ECoG–BOLD coupling, these data cannot exclude lower-frequency contributions or separate state and regional effects from differences in signal quality, coverage or preprocessing. Within these limits, multi-second gamma-band power propagation provided the clearest positive electrophysiological match to the fMRI-derived PG among the bands examined, most robustly during wakefulness and NREM sleep.

### Propagation speed scales with brain volume across species

Across awake species, estimated multi-second wave speed rose about tenfold, from 1.10 to 10.87 mm/s, over a more than 3,000-fold range of species-mean brain volume (Fig. 4a), an association that persisted after accounting for repetition time and other acquisition or preprocessing covariates (Table 1). Because speed was estimated from a species-specific cortical geodesic distance and traversal time, rather than the duration of the trough-to-trough candidate-event window, the speed–volume relationship combines spatial and temporal contributions. Consistent with the estimated log–log exponent of 0.29, near the 1/3 exponent expected for linear brain dimensions, observed species-specific mean traversal times remained within approximately 10–14 s across all four species despite modest species differences, yielding a nearly flat log–log relationship with brain volume (slope = −0.029; solid observed fit in Fig. 6a). By contrast, if wave speed were invariant across species, remaining fixed at the mouse speed in rats, marmosets and humans, crossing the longer cortical geodesic path from mice (9.5 mm) to humans (80 mm) would prolong traversal time nearly tenfold, from ∼12 s to ∼98 s (slope = 0.262; dashed comparison fit in Fig. 6a). This theoretical comparison demonstrates that allometric speed scaling arises primarily because vastly larger cortices are traversed within a similar ∼10–14 s window rather than with proportionally longer traversal durations. Contrasting our observed allometric scaling against this species-invariant speed baseline in Fig. 6a places two constraints on underlying propagation mechanisms. If waves advanced across the cortex via local steps of fixed physical length and delay across species, larger brains would require proportionally more steps and follow that steep theoretical slowdown in Fig. 6a. Conversely, monosynaptic axonal conduction acts over tens of milliseconds and is far too fast to set a 10–14 s window. Viable mechanisms must therefore account for both how activity progresses sequentially along the cortical hierarchy over ∼10–14 s (Fig. 6b) and how that sequence spans much greater cortical distances within a similar time window so that speed scales allometrically with brain size across species (Fig. 6c).

The first candidate mechanism is intracortical wave propagation via corticocortical connections (Fig. 6b, top). In macaques, slow fluctuations in gamma-band power travel along the cortical hierarchy over 5–10 s^3^, and interareal projections typically extend farther than in mice^33^, consistent with stronger weighting of functional connectivity toward long cortical distances in humans (Fig. 4c). Whereas predominantly short-range connections in mice recruit nearby cortical areas sequentially, long-range corticocortical connections in larger brains could bridge distant areas with similar delays (Fig. 6c, top).

The second candidate mechanism is the cortical projection of a thalamic wave, whereby cortical areas inherit their activation order from subcortical waves without requiring sequential intracortical relays (Fig. 6b, middle). Thalamic calcium waves reach cortex in embryonic mouse slices^34^, and slow BOLD waves progress in parallel through the human thalamus and cortex^6^. During human sensorimotor-to-default-mode waves, posterior sensory thalamic regions were active earlier than anterior and medial regions^7^, and in two quasi-periodic fMRI patterns, thalamic BOLD peaks preceded those in the corresponding cortical association networks by a median of 2.9 s^11^. Similarly timed thalamic waves across species could therefore project to more widely separated cortical targets in larger brains, yielding faster apparent cortical propagation (Fig. 6c, middle).

The third candidate mechanism is shared subcortical neuromodulation, whereby a common ascending input evokes hierarchically ordered cortical response peaks, with transient modulatory deactivations driving regional cortical responses that peak at progressively longer lags along the hierarchy through differences in local receptor profiles, excitability or response kinetics (Fig. 6b, bottom). In humans, widespread cortical BOLD increases coincided with focal decreases in the basal forebrain and dorsal midline thalamus^35^, and frontal-to-sensory cortical waves followed phasic signal increases in the locus coeruleus relative to the nucleus basalis of Meynert^36^. Furthermore, enhancing noradrenergic signaling with atomoxetine accelerated cortical waves in humans^37^, providing causal evidence that neuromodulatory tone regulates cortical wave timing. Widespread neuromodulatory projections could thus evoke similarly timed cortical response delays across wider cortical distances in larger brains (Fig. 6c, bottom). Together, these three candidate mechanisms show how longer-range corticocortical relays, projected thalamic waves or conserved regional delays to shared neuromodulatory input could each preserve a ∼10–14 s traversal window (Fig. 6a) across expanding cortices, accounting for allometrically scaled wave speed across species.

### Candidate mechanisms underlying state-dependent propagation timing

Across states of consciousness, wave speed slowed markedly during human NREM2–3 and more modestly during REM sleep relative to wakefulness, did not change significantly under human propofol anesthesia or across mouse sleep stages, and was higher in the mouse dexmedetomidine cohort (Fig. 5). Because cortical dimensions are fixed within each species, these state-dependent speed shifts reflect changes in cortical traversal time. Maintained speed under propofol, higher speed under dexmedetomidine and persistent macroscale propagation during sleep do not contradict transcranial magnetic stimulation–electroencephalography (EEG) studies reporting reduced cortical effective connectivity during NREM sleep^38^ and midazolam-induced loss of consciousness^39^: effective connectivity indexes causal interregional influence, whereas our speed measure reflects the apparent rate of peak-time lag progression and can change through altered interregional delays without implying stronger corticocortical integration. Differences between human and mouse sleep may partly reflect lighter head-fixed NREM sleep in mice compared with consolidated all-night human sleep. The contrasting anesthetic results in mice and humans should likewise be interpreted cautiously, as dexmedetomidine and propofol act through distinct neural and neurovascular mechanisms^30,31^ and the dexmedetomidine mice were scanned as a separate cohort at a shorter repetition time.

Within the framework of Fig. 6b, state-dependent shifts in propagation timing along a fixed cortical anatomy could arise through any of the three non-exclusive candidate mechanisms. Under intracortical propagation (Fig. 6b, top), although structural projections are fixed, sleep and anesthesia alter local excitation–inhibition balance, slow-wave bistability and effective long-range corticocortical coupling, which could change per-step integration delays or shift recruitment toward slower, more local steps (consistent with slower waves in human NREM2–3). Under thalamic wave projection (Fig. 6b, middle), state-dependent shifts in thalamocortical firing modes and rhythmogenesis could alter the pace of subcortical waves relayed to cortex. Under shared subcortical neuromodulation (Fig. 6b, bottom), reorganizing ascending tone across sleep and anesthesia could compress or stretch cortical lag progression via spatially heterogeneous receptor and transporter distributions^40^ or state-sensitive regional excitability and hemodynamic latencies. This aligns with evidence that multi-second fMRI waves track ongoing arousal fluctuations^3,6^ and shifts between sensory encoding and memory retrieval^7^. Distinguishing intracortical, thalamic and neuromodulatory contributions across brain sizes and states will therefore require simultaneous subcortical and cortical electrophysiological or neuromodulator recordings alongside targeted perturbations.

### Technical considerations and limitations

Head motion is a well-known confound in resting-state fMRI, capable of introducing artifactual correlations and distance-dependent spatial biases^41,42^. To evaluate sensitivity to residual motion after preprocessing, we quantified the proportion of preprocessed voxel- or vertex-wise signal variance explained by framewise head motion using robust regression. Propagation–PG correspondence persisted after both spatial maps were spatially residualized against this motion-variance estimate (Figs. S4–S6). This indicates that the observed propagation–PG alignment is not driven by linear framewise motion-related variance.

Beyond head motion, intrinsic spatial autocorrelation and preprocessing spatial smoothing could inflate the apparent significance of correlations between propagation profiles and PGs. Although all propagation–PG correlations were evaluated with 10,000-rotation spin tests across both rotation scenarios (rotating either map while holding the other fixed; see *Methods*), spatial smoothing applied during preprocessing could still elevate spin-test false-positive rates. We generated *m* = 300 simulated Gaussian noise maps for each species and cohort by drawing independent standard normal values across vertices or voxels and smoothing them with the same spatial smoothing parameters used during fMRI preprocessing. Pairing each simulated noise profile with the corresponding PG and repeating the 10,000-rotation spin test across both scenarios showed that empirical false-positive rates at α = 0.05 (the proportion of simulated maps reaching *p*_spin_ ≤ 0.05) remained between 0.33% and 3.33% across all species and states, well within the nominal 5% level. Moreover, no simulated noise map yielded a *p*_spin_ at or below the observed *p*_spin_ in any primary comparison (*l* = 0), corresponding to a noise-adjusted significance of *p*_adjusted_ = (*l* + 1)/(*m* + 1) = 0.0033 throughout.

Additional checks assessed consistency across analysis spaces and human cohorts. Because our primary analyses combined cortical surface data for primates with volumetric data for rodents, we compared both representations in the Human Connectome Project–Young Adult (HCP-YA) 7.0 T dataset (Table S1). Group-level propagation–PG correlations (Pearson *r* = 0.91 in surface versus 0.92 in volume space) and mean wave speeds (11.22 versus 11.20 mm/s) were closely matched, supporting consistency of the aggregate estimates, although slightly different participant subsets and a shared species-level geodesic distance mean that this comparison does not establish participant- or event-level equivalence. Separately, awake recordings from the human anesthesia cohort (Dataset 6; Table S1) reproduced the predominance of bottom-up over top-down occupancy (20.82% versus 12.34%) observed in the all-night sleep cohort (Dataset 5), whereas its ∼30% higher mean awake speed (11.79 versus 9.11 mm/s) may reflect differences in participant vigilance, acquisition or aggregation that the present comparison does not separate.

Several limitations remain. First, fMRI cannot resolve fast oscillatory dynamics; while mouse ECoG provides electrophysiological support, evaluating frequency-specific phase waves and regional hemodynamic latencies requires multimodal recordings across additional species. Second, anesthetic effects depend on agent, dose and scan parameters and may not generalize across drugs. Third, our cross-species regressions rest on four species, so disentangling brain volume, gyrification, long-range connectivity and lineage requires broader comparative sampling. Fourth, because wakefulness was defined by dataset-specific scoring or acquisition labels, residual effects of brief induction anesthesia prior to awake scanning in rats and unrecognized drowsiness in scans without electrophysiological sleep scoring cannot be excluded. Finally, cortical dynamics outside the detected hierarchy-aligned events (66–82% of awake scan time) remain uncharacterized, and establishing test–retest reliability is required before testing whether propagation metrics relate to cognition or clinical conditions.

## Conclusion

Using a common lag-mapping framework in awake mice, rats, marmosets and humans, we show that multi-second fMRI waves align with the cortical hierarchy, as indexed by each species’ and state’s PG, and that this alignment persists during sleep and anesthesia in mice and humans while directional balance shifts. In simultaneous mouse ECoG–fMRI recordings, multi-second gamma-band power propagation corresponds most strongly and positively to the fMRI-derived PG. Estimated wave speed, by contrast, shifts with state of consciousness and scales allometrically with species-mean brain volume: because awake cortical traversal times remain within approximately 10–14 s across a more than 3,000-fold volume range, larger cortices are crossed at higher speeds over a comparable multi-second window. By linking time-averaged connectivity gradients to state-dependent wave dynamics across rodents and primates, this comparative framework provides a quantitative baseline for bridging preclinical and human studies of how large-scale cortical activity is organized across brain scales and reorganized during sleep, anesthesia and arousal transitions.

## Methods

### Datasets

This study analyzed eight publicly available datasets comprising 564 h of resting-state fMRI from a total of 372 individuals retained after exclusions (Table S1) across mice, rats, marmosets and humans (Fig. S13). Recordings spanned wakefulness in all four species and sleep and anesthesia in mice and humans, including simultaneous ECoG–fMRI in awake and sleeping mice. Datasets 1–6 supported the primary cross-species and state-dependent analyses, and Datasets 7 and 8 provided additional human observations for the brain-volume–speed analyses in Fig. 4a and Table 1; Dataset 8 was also used to compare surface- and volume-based estimates. Initial sample sizes, demographic information, exclusion counts and final analysis sample sizes are summarized in Table S1. All individuals in the analyzed source cohorts were retained for Datasets 2, 4 (all 26 marmosets in the 7.0 T NIH cohort), 6 and 7, whereas subsets were analyzed for Datasets 1, 3, 5 and 8.

All original animal procedures and human studies received ethical approval from the respective institutional animal care and use committees or institutional review boards/research ethics committees, with informed consent obtained from all human participants, and secondary reanalysis was approved by the Research Ethics Review Committee of ShanghaiTech University. Cohort selections, acquisition parameters and source publications containing full ethical details are provided for each dataset below.

#### (1) Mouse wakefulness and sleep resting-state ECoG-fMRI data

A total of 46 4-h sessions were obtained from 24 male C57BL/6J mice (20–30 g), including 27 ECoG–fMRI sessions from 14 mice and 19 local field potential (LFP)–fMRI sessions from 10 mice^43^. After 7 days of recovery from electrode implantation, mice underwent 7 days of habituation to head restraint and recorded MRI noise in daily 4-h sessions, with noise intensity increased progressively across days. Following habituation, mice were head-fixed and scanned without anesthesia during wakefulness and spontaneous NREM and REM sleep. All MRI data were acquired on a 9.4 T Bruker scanner (BioSpec 94/30 USR, Bruker BioSpin, Ettlingen, Germany) equipped with an 86-mm volume transmit coil and a single-loop mouse head receive coil. Structural images were acquired using a T2-weighted rapid acquisition with relaxation enhancement (RARE) sequence: repetition time (TR) = 3,200 ms, echo time (TE) = 34 ms, field of view (FOV) = 18 × 9 mm², matrix size = 256 × 128, in-plane resolution = 70 × 70 μm², 22 slices, and slice thickness = 400 μm. Functional images were acquired using a gradient-echo echo-planar imaging (EPI) sequence: TR = 2,000 ms, TE = 14 ms, flip angle = 70°, matrix size = 90 × 45, nominal in-plane resolution = 200 × 200 μm², 22 slices, slice thickness = 400 μm, and 7,200 volumes per session. Simultaneous ECoG signals were recorded at a sampling rate of 24,414 Hz (Tucker-Davis Technologies, Alachua, FL, USA) and filtered online during acquisition using a 0.1-Hz high-pass filter and notch filters at 50, 100 and 150 Hz; notch filtering was omitted for LFP recordings. The animal experiments were approved by the Animal Care and Use Committee of the Institute of Neuroscience, Chinese Academy of Sciences.

#### (2) Resting-state fMRI data of dexmedetomidine-anesthetized mice

A total of 15 male C57BL/6 mice (20–30 g) were first imaged awake and re-imaged approximately 1 week later under dexmedetomidine anesthesia^44^; only the anesthetized recordings were analyzed in the present study. For anesthesia induction, mice were initially exposed to 3.5% isoflurane, followed by 1.5% isoflurane during preparation. Dexmedetomidine (0.025 mg/kg) was injected intraperitoneally, after which isoflurane was discontinued; after 10 min, a continuous dexmedetomidine infusion (0.05 mg/kg/h) was maintained to sustain anesthesia. During imaging, mice received an inspired gas mixture of ∼37% O_2_ (20% O_2_ balanced with 80% medical air), and respiration was monitored using a pneumatic pillow. MRI data were acquired on a 9.4 T Bruker scanner (BioSpec 94/30 USR, Bruker BioSpin, Ettlingen, Germany) equipped with an 86-mm volume transmit coil and a four-channel phased-array cryogenic mouse head receive coil. Structural images were acquired using a T2-weighted RARE sequence: TR = 3,300 ms, TE = 33 ms, FOV = 16 × 16 mm², matrix size = 256 × 256, 20 slices, and slice thickness = 0.5 mm. Functional images were acquired using a gradient-echo EPI sequence: TR = 1,000 ms, TE = 15 ms, FOV = 15.975 × 12.15 mm², matrix size = 71 × 54, 20 slices, slice thickness = 0.5 mm, and 600 volumes per run. The animal experiments were approved by the Institutional Animal Care and Use Committee of ShanghaiTech University.

#### (3) Resting-state fMRI data of awake rats

Data were drawn from a cohort of 90 adult male Long-Evans rats (300–500 g)^45^. Before imaging, rats underwent 7 days of habituation to the restraint system and a confined mock MRI environment with prerecorded scanner sounds, with daily exposure increasing from 15 to 30, 45 and then 60 min and maintained at 60 min on days 4–7. Animals were briefly anesthetized with 2–4% isoflurane during positioning in a custom head restrainer integrated with the radiofrequency (RF) coil; isoflurane was then discontinued, and scanning began approximately 10–15 min later. All MRI data were acquired on a 7.0 T magnet interfaced with a Bruker console (Bruker BioSpin, Billerica, MA, USA) equipped with a birdcage head coil. Structural images were acquired using a T2-weighted RARE sequence: TR = 1,500 ms, TE = 8 ms, FOV = 32 × 32 mm², matrix size = 256 × 256, 20 slices, and slice thickness = 1 mm. Functional images were acquired using a gradient-echo EPI sequence: TR = 1,000 ms, TE = 15 ms, flip angle = 60°, FOV = 32 × 32 mm², matrix size = 64 × 64, 20 slices, slice thickness = 1 mm, and 600–1,200 volumes per run (2–4 runs per rat). The animal experiments were approved by the Institutional Animal Care and Use Committee of the Pennsylvania State University.

#### (4) Resting-state fMRI data of awake marmosets

Resting-state fMRI data from all 26 marmosets (7 females, 19 males; age = 1.88–9.00 years) in the NIH cohort were analyzed in the present study^46^. All marmosets underwent 3–4 weeks of acclimatization to awake MRI, during which training progressively introduced body restraint in an MRI-compatible cradle, recorded scanner sounds in a mock MRI environment and head restraint using individually fitted helmets, with exposure duration increased gradually. Following training, animals were scanned without anesthesia in a natural sphinx position, with their heads restrained by anatomically conforming 3D-printed helmets. All MRI data were acquired on a 7.0 T Bruker scanner (Bruker BioSpin, Billerica, MA, USA) equipped with a custom-built RF coil. Structural images were acquired using a T2-weighted RARE sequence: TR = 6,000 ms, TE = 9 ms, flip angle = 90°, FOV = 28 × 36 mm², matrix size = 112 × 144, 38 slices, and slice thickness = 0.5 mm. Functional images were acquired using a gradient-echo EPI sequence: TR = 2,000 ms, TE = 22.2 ms, flip angle = 70.4°, FOV = 28 × 36 mm², matrix size = 56 × 72, 38 slices, slice thickness = 0.5 mm, and 512 volumes (17 min) per run. The animal experiments in this cohort were approved by the Animal Care and Use Committee of the National Institute of Neurological Disorders and Stroke, National Institutes of Health.

#### (5) Human all-night sleep EEG-fMRI data (OpenNeuro Dataset ds005127)

From a cohort of 16 healthy participants, we analyzed the 12 individuals who completed whole-night simultaneous resting-state EEG–fMRI recordings on two consecutive nights (8 females, 4 males; age = 24.0 ± 3.5 years, mean ± SD)^47^. Recordings were conducted from approximately 23:00 to 07:00 on each night without prior sleep deprivation. MRI data were acquired on a 3.0 T, 70-cm-bore MAGNETOM Skyra scanner (Siemens Healthcare, Erlangen, Germany) equipped with a 20-channel head coil. Among the 12 included participants, 11 had structural images acquired during the second-night session using a T1-weighted three-dimensional magnetization-prepared rapid gradient-echo (3D MPRAGE) sequence: TE = 3.3 ms, inversion time (TI) = 1,100 ms, flip angle = 7°, matrix size = 256 × 256 × 176, and isotropic voxel size = 1 × 1 × 1 mm³. For the remaining participant, who lacked a second-night structural scan, a clinical T1-weighted image acquired on a 3.0 T Signa HDxt scanner (GE Healthcare, Waukesha, WI, USA) was used: TE = 2.736 ms, TI = 725 ms, flip angle = 6°, matrix size = 256 × 256 × 176, and voxel size = 0.875 × 0.875 × 1 mm³. Functional images were acquired using a gradient-echo EPI sequence: TR = 3,000 ms, TE = 36 ms, FOV = 240 × 180 mm², matrix size = 96 × 72, nominal in-plane resolution = 2.5 × 2.5 mm², 50 slices, slice thickness = 2 mm, interslice gap = 0.5 mm, two-fold generalized autocalibrating partially parallel acquisitions (GRAPPA) acceleration, and slice acquisition time = 60 ms. Simultaneous EEG data were recorded at 5,000 Hz using BrainVision Recorder (Brain Products GmbH, Gilching, Germany) synchronized to the MRI scanner clock via a hardware interface (SyncBox) for gradient-artifact correction. The original study was approved by the National Institutes of Health Combined Neuroscience Institutional Review Board, and all participants provided informed consent.

#### (6) Resting-state fMRI data of humans during wakefulness and propofol-induced deep anesthesia (OpenNeuro Dataset ds003171)

Resting-state fMRI data were obtained from 17 healthy participants (4 females, 13 males; age = 24 ± 5 years, mean ± SD)^48^, and awake and deep-anesthesia recordings from all 17 participants were analyzed here. Intravenous propofol was administered across four levels of sedation defined according to the Ramsay scale; the deep-anesthesia condition corresponded to Ramsay level 5, in which participants were unresponsive to verbal commands but arousable by light physical stimulation. MRI data were acquired on a 3.0 T MAGNETOM PrismaFIT scanner (Siemens Healthcare, Erlangen, Germany) equipped with a 32-channel head coil. Structural images were acquired using a T1-weighted 3D MPRAGE sequence: TE = 4.25 ms, flip angle = 9°, matrix size = 240 × 256 × 192, and voxel size = 1 × 1 × 1 mm³. Functional images were acquired using a gradient-echo EPI sequence: TR = 2,000 ms, TE = 30 ms, flip angle = 75°, matrix size = 64 × 64, voxel size = 3 × 3 × 3 mm³, 33 slices, interslice gap = 25%, and 256 volumes per run. The original study was approved by the Health Sciences Research Ethics Board and Psychology Research Ethics Board of Western University, and all participants provided written informed consent.

#### (7) Human sleep resting-state EEG–fMRI data (OpenNeuro Dataset ds003768)

Resting-state EEG–fMRI data were obtained from 33 healthy participants (16 females, 17 males; age = 22.1 ± 3.2 years, mean ± SD) during wakefulness and natural sleep^49^. Only the awake recordings were analyzed in the present study. MRI data were acquired on a 3.0 T MAGNETOM PrismaFIT scanner (Siemens Healthcare, Erlangen, Germany) equipped with a 20-channel receive-array head coil. Structural images were acquired using a T1-weighted 3D MPRAGE sequence: TR = 2,300 ms, TE = 2.28 ms, flip angle = 8°, FOV = 256 mm, matrix size = 256 × 256 × 192, voxel size = 1 × 1 × 1 mm³, and two-fold in-plane acceleration. Functional images were acquired using a gradient-echo EPI sequence designed to minimize Faraday currents: TR = 2,100 ms, TE = 25 ms, FOV = 240 mm, voxel size = 3 × 3 × 4 mm³, and 35 interleaved slices. Simultaneous EEG data were acquired using a 32-channel MRI-compatible BrainAmp system (Brain Products GmbH, Gilching, Germany), with simultaneous electrocardiography (ECG) recording for artifact correction and scanner volume triggers recorded as R128 markers. The original study was approved by the Institutional Review Board at the Pennsylvania State University, and all participants provided written informed consent.

#### (8) Human Connectome Project–Young Adult 7.0 T resting-state fMRI data (HCP-YA)

Resting-state fMRI data were drawn from the HCP-YA S1200 7.0 T release. The present analysis included 174 healthy participants (106 females, 68 males; age = 29.4 ± 3.3 years, mean ± SD)^50^; available preprocessed derivatives included 174 participants for volume-based analyses and 173 participants for surface-based analyses (Table S1). Structural MRI data were acquired on a customized 3.0 T Connectome Skyra scanner (Siemens Healthcare, Erlangen, Germany) equipped with a 32-channel head coil, and functional MRI data were acquired on a 7.0 T MAGNETOM scanner (Siemens Healthcare, Erlangen, Germany) equipped with a Nova Medical head-only transmit coil and 32-channel receive head coil. Structural images were acquired using a T1-weighted 3D MPRAGE sequence: TR = 2,400 ms, TE = 2.14 ms, TI = 1,000 ms, flip angle = 8°, FOV = 224 × 224 mm², matrix size = 320 × 320, isotropic voxel size = 0.7 × 0.7 × 0.7 mm³, 256 sagittal slices, and two-fold GRAPPA acceleration. Functional images were acquired using a gradient-echo EPI sequence with alternating anterior–posterior and posterior–anterior phase-encoding directions (and a vitamin E capsule marking left–right orientation): TR = 1,000 ms, TE = 22.2 ms, flip angle = 45°, matrix size = 130 × 130, isotropic voxel size = 1.6 × 1.6 × 1.6 mm³, 85 slices, two-fold in-plane GRAPPA acceleration, multiband factor = 5, 7/8 partial Fourier sampling, echo spacing = 0.64 ms, and bandwidth = 1,924 Hz/pixel. The HCP project was approved by the Institutional Review Board of Washington University, and informed consent was obtained from all participants.

### Preprocessing of datasets

#### (1) Mouse wakefulness and sleep resting-state ECoG-fMRI data

fMRI preprocessing was performed using SPM12^51^ (https://www.fil.ion.ucl.ac.uk/spm/software/spm12/) and custom scripts. Brain extraction was first performed manually using ITK-SNAP^52^ (http://www.itksnap.org/). Functional images then underwent slice-timing correction and rigid-body motion correction, followed by rigid-body registration to the session-specific structural image. To mitigate physiological and motion artifacts, nuisance regression removed the six estimated motion parameters, their first temporal derivatives, and the first 40 principal components extracted from non-brain tissue signals. Functional images were nonlinearly normalized to a study-specific mouse template^43,53^ (https://atlas.brain-map.org/), spatially smoothed in-plane with a Gaussian kernel (full width at half maximum [FWHM] = 0.6 mm), temporally bandpass filtered (0.001–0.1 Hz), and standardized voxelwise (zero mean, unit variance).

For simultaneous electrophysiological recordings, MR gradient artifacts were removed offline using the fMRI Artifact Slice Template Removal (FASTR) algorithm^54^, which iteratively constructs and subtracts a trigger-synchronized artifact template from the raw signals. Noisy ECoG channels were interpolated using a weighted average of neighboring channels, as in a previous study^43^, and cleaned signals were downsampled to 1,024 Hz. To derive band-limited power, spectrograms (1–100 Hz) were computed using a multi-taper time–frequency transformation (window length = 1 s, step size = 0.2 s, 5 tapers) via the Chronux toolbox, log-transformed (dB), standardized within each frequency bin (zero temporal mean, unit variance), and averaged into five canonical frequency bands: delta (1–4 Hz), theta (5–8 Hz), alpha (9–15 Hz), beta (17–32 Hz) and gamma (42–95 Hz). We used the NREM and REM labels provided with the source dataset^43^; as is conventional in mouse sleep studies, NREM was not subdivided^43,55^.

For fMRI propagation and speed analyses, a common slice range was fixed to maximize coverage of target cortical regions; 16 sessions were excluded because multiple slices within this coverage contained no voxels with a temporal signal-to-noise ratio (tSNR) greater than 7.5. The final retained dataset comprised 30 sessions from 18 mice, including 13 ECoG–fMRI sessions from 8 mice and 17 LFP–fMRI sessions from 10 mice (Table S1). State-specific fMRI speed analyses used eligible segments within this retained set, comprising 30 sessions from 18 mice for wakefulness and NREM sleep and 22 sessions from 15 mice for REM sleep.

#### (2) Resting-state fMRI data of dexmedetomidine-anesthetized mice

To ensure comparability, fMRI preprocessing followed a pipeline similar to Dataset 1 using SPM12 and custom scripts. Images were first manually reoriented to improve registration accuracy, followed by rigid-body motion correction and registration to the structural image. Nuisance regression removed the six motion parameters, their first temporal derivatives, and the first 40 principal components extracted from non-brain tissue signals. Functional images were spatially normalized to the mouse template as in Dataset 1, smoothed in-plane (FWHM = 0.6 mm), temporally bandpass filtered (0.001–0.1 Hz), and standardized voxelwise (zero mean, unit variance). All 15 mice were retained after preprocessing (Table S1).

#### (3) Resting-state fMRI data of awake rats

fMRI preprocessing in MATLAB began by removing the first 10 volumes of each run, followed by rigid-body head-motion correction, manual rigid-body registration to an anatomical template^56^, and deformable spatial normalization to the same template. Framewise displacement (FD) was calculated from the six realignment parameters as the sum of absolute frame-to-frame changes in the three translation and three rotation parameters, with rotations converted to displacements assuming a 5-mm cortical radius; volumes with FD greater than 0.2 mm, along with one immediately preceding and one following volume, were censored. Motion parameters and noise independent component analysis (ICA) components were regressed out, followed by in-plane spatial smoothing (FWHM = 1 mm), temporal bandpass filtering (0.001–0.1 Hz), and voxelwise standardization (zero mean, unit variance). Runs in which unique removed volumes (including the initial 10 volumes and censored frames) exceeded 10% of total volumes were excluded. Of the 90 rats, 13 were excluded because all runs exceeded this 10% frame-removal threshold or lacked a continuous retained segment longer than 100 volumes, leaving 77 rats for the hierarchy-alignment analysis; an additional 14 rats were excluded owing to structural-image motion artifacts or an absence of qualified propagation events, leaving 63 rats for the speed–volume analysis (Table S1).

#### (4) Resting-state fMRI data of awake marmosets

fMRI data were preprocessed using a custom pipeline combining AFNI (v18.0.11)^57^, FSL (v5.1)^58^, ANTs (v2.1)^59^ and Connectome Workbench (v1.5.0)^60^. Functional volumes underwent slice-timing correction (AFNI 3dTshift), rigid-body motion correction (AFNI 3dvolreg), and EPI susceptibility distortion correction (FSL topup). Nuisance regression removed the motion parameters, their first temporal derivatives, and mean white matter and cerebrospinal fluid signals, followed by temporal bandpass filtering (0.01–0.1 Hz). Filtered volumes were nonlinearly normalized to the Marmoset Brain Mapping v3 (MBMv3) template^61^ using ANTs, projected onto the cortical surface using Connectome Workbench, smoothed on the surface with a Gaussian kernel of standard deviation 1.5 mm (FWHM ≈ 3.53 mm; wb_command -cifti-smoothing), and standardized vertexwise (zero mean, unit variance). All 26 marmosets were retained after preprocessing (Table S1).

#### (5) Human all-night sleep EEG-fMRI data (OpenNeuro Dataset ds005127)

fMRI data were preprocessed using AFNI with a customized afni_proc.py pipeline^47^. Functional volumes underwent despiking, removal of slow polynomial trends, and physiological noise regression using two cardiac and respiratory harmonics from a modified RETROICOR^62^ model, followed by slice-timing correction, rigid-body motion correction, and nonlinear normalization to the standard Talairach template (TT_N27_SSW)^63^. Motion parameters and their first temporal derivatives were regressed out, and volumes with FD greater than 0.2 mm (plus immediately adjacent volumes) were censored. Preprocessed volumes were transformed from Talairach to Montreal Neurological Institute 152-subject template (MNI152) space (adwarp), converted to NIfTI format (3dAFNItoNIFTI), and projected to CIFTI surface format (ciftify_vol_result)^64^, followed by surface smoothing (FWHM = 4 mm; wb_command -cifti-smoothing), temporal bandpass filtering (0.001–0.1 Hz), and vertexwise standardization (zero mean, unit variance). Sleep-stage labels provided with the source dataset^47^ were used in the present study. All 12 participants were retained after preprocessing (Table S1).

#### (6) Resting-state fMRI data of humans during wakefulness and propofol-induced deep anesthesia (OpenNeuro Dataset ds003171)

fMRI preprocessing was performed using the Data Processing Assistant for Resting-State fMRI (DPARSF)^65^. Functional volumes underwent rigid-body realignment, slice-timing correction, co-registration to the structural image, nonlinear spatial normalization to MNI152 space^66^ via DARTEL, and spatial smoothing with a Gaussian kernel (FWHM = 4 mm). Nuisance regression removed mean cerebrospinal fluid and white matter signals alongside motion parameters, followed by temporal bandpass filtering (0.01–0.1 Hz) and voxelwise standardization (zero mean, unit variance). All 17 participants were retained after preprocessing (Table S1).

#### (7) Human sleep resting-state EEG–fMRI data (OpenNeuro Dataset ds003768)

fMRI volumes underwent rigid-body motion correction, brain extraction, rigid-body co-registration to the T1-weighted structural image, and nonlinear normalization to a 2-mm MNI152 template. Volumes exceeding an FD threshold of 0.4 mm were scrubbed and temporally interpolated to preserve temporal continuity, followed by spatial smoothing (FWHM = 6 mm), temporal bandpass filtering (0.01–0.1 Hz), and voxelwise standardization (zero mean, unit variance). In the source dataset^49^, simultaneous EEG data were cleaned of MR gradient artifacts via R128-triggered average artifact subtraction, low-pass filtered, downsampled to 500 Hz, and cleaned of ballistocardiogram artifacts via ECG-driven QRS template subtraction; the resulting sleep-stage labels provided with this dataset^49^ were used to select awake recordings in the present study. All 33 participants were retained after preprocessing (Table S1).

#### (8) Human Connectome Project–Young Adult 7.0 T resting-state fMRI data (HCP-YA)

Analyses used preprocessed 7.0 T derivatives from the HCP Minimal Preprocessing Pipelines^67^, incorporating a 2,000-s high-pass filter and ICA-FIX denoising^68^. For cortical surface analyses (59,412 cortical grayordinates), MSMSulc-registered^69^ Atlas_hp2000_clean CIFTI time series and corresponding midthickness surfaces underwent additional surface smoothing in Connectome Workbench (FWHM = 6 mm), temporal bandpass filtering (0.001–0.1 Hz), and vertexwise standardization (zero mean, unit variance) within each run. For volumetric comparison analyses, existing volumetric derivatives underwent spatial smoothing (FWHM = 4.8 mm), temporal bandpass filtering (0.001–0.1 Hz), and voxelwise standardization within each run. In total, 173 participants were retained for surface-based analyses and 174 participants were retained for volume-based analyses (Table S1).

### fMRI functional connectivity gradient analysis

To define the principal axis of the macroscale cortical hierarchy, functional connectivity gradients were computed using Diffusion Map Embedding^8^, a non-linear dimensionality reduction technique that decomposes the high-dimensional functional connectome into low-dimensional components. The first component (Principal Gradient, PG) operationalizes the cortical hierarchy by capturing the dominant spatial axis of functional connectivity variation across the cortex.

For each species and state of consciousness, resting-state fMRI time series were segmented according to the sleep or state scoring defined in previous studies^43,47,49^. To ensure reliable connectivity estimates, stable consecutive segments from one individual were extracted using the following minimum duration criteria: 500 volumes for mouse awake, NREM, and anesthesia; 300 volumes for mouse REM; 540 volumes for rat; 512 volumes for marmoset; 160 volumes for all human awake and sleep states; and 256 volumes for human anesthesia. Within each segment, pairwise Pearson correlations were computed between all brain regions to yield a functional connectivity matrix. Segment-level matrices were averaged across all segments within a state to generate a robust group-level functional connectome.

The group averaged functional connectome for each state served as input to diffusion mapping. In this framework, brain regions are treated as nodes and connectivity strengths as weighted edges. Diffusion mapping models how information would flow across this network, emphasizing robust connections that persist over longer diffusion times. The first principal component from this embedding defines the dominant axis of functional variation for that state.

### Propagation analysis of multi-second cortical waves

To characterize the spatiotemporal dynamics of multi-second cortical waves, we computed their principal propagation profile using a procedure (Fig. S14) adapted from established methods^3^. This approach identifies the dominant, consistent pattern of local cortical signal delay from the fMRI global signals.

First, the global signal was computed by averaging the preprocessed time series across all cortical vertices (or voxels)^70^. We defined discrete candidate propagation events by segmenting the time series based on the troughs (local minima) of the global signal. Each segment, bounded by two consecutive troughs, represented a single propagation event. Within each segment, analysis was restricted only to where the global signal amplitude was positive.

For every cortical vertex (or voxel) within a segment, we identified the time point of the maximum signal amplitude. The relative time lag was calculated as the difference between the vertex’s (or voxel’s) peak time and the peak time of the global signal within that segment. To ensure robust detection, if multiple peaks were present at a vertex (or voxel), the peak with the largest amplitude was selected. Vertices (or voxels) where no peak was detected or where the maximum amplitude was negative were considered inactive for that specific event and assigned a “not a number” (NaN) value for their time lag.

If more than 20% of the total number of vertices (or voxels) were NaN, then such segments were excluded from further analysis. To handle missing data while preserving spatial continuity in the remaining segments, we applied an iterative spatial interpolation: Vertices (or voxels) with NaN values were filled with the mean time lag of their immediate spatial neighbors, provided at least 50% of those neighbors had valid values. This process was repeated iteratively until all missing data were resolved in this segment.

Lag maps from these segments were concatenated to form the group-level propagation-profile matrix. To avoid circularity, no threshold based on correlation with the principal functional connectivity gradient (PG) was applied when constructing this matrix in the present study. Singular value decomposition (SVD) identified the dominant propagation profile, with the first left singular vector designated as the principal propagation profile.

To evaluate if multi-second cortical waves propagate along cortical hierarchy, for each species and consciousness state, we evaluated the spatial similarity between PG and principal propagation profile. Because the somatomotor network (SMN) is robustly defined across all four species, it was used here as a common reference. Specifically, each PG was sign-adjusted such that SMN occupied the negative pole, whereas the transmodal association regions in mice, rats, and humans, and the visual cortex in marmosets positioned to the positive pole. For principal propagation profile, similar sign adjustment was performed so that the SMN occupied the negative pole. Next, the median time lag of the SMN vertices (or voxels) was further subtracted from all cortical lag values, which centered the SMN at zero lag. Together, these steps established a consistent polarity across all PGs and propagation profiles. Spatial similarity between the two was then quantified using Pearson’s correlation coefficient (r) for each species and consciousness state, with statistical significance evaluated using spin tests (see *Spatial permutation analysis of propagation-hierarchy alignment*).

To facilitate a unified comparison of propagation trajectories across species, cortical regions were mapped onto a common functional nomenclature based on the 7-network parcellation (Visual, Somatomotor, Dorsal Attention, Salience, Limbic, Control, and Default Mode)^71^. In humans, cortical regions were assigned directly using the existing 7-network parcellation atlas^71^. In mice and rats, anatomical regions were assigned across the seven networks based on rodent–human functional homologies reviewed elsewhere^72^. In marmosets, to preserve the native boundaries of the 15 data-driven cortical networks from the primary cortical surface map of the Marmoset Brain Mapping atlas (version 4; MBMv4)^46^, whole MBMv4 networks were grouped into six of the seven canonical networks based on their cortical coverage and functional descriptions in the atlas. Dorsal Attention was omitted in marmosets because MBMv4 does not isolate a standalone dorsal attention network, instead partitioning putative dorsal-attention territories across adjacent networks (e.g., frontoparietal, higher-order visual, and premotor networks). The derived cross-species network maps have been deposited in the repository accompanying this study (see *Data Availability* section).

To characterize propagation direction relative to the cortical hierarchy, the seven intrinsic networks were ordered based on their mean PG score. Specifically, the PG values of all constituent regions within a network were averaged, and networks were arranged from lowest (unimodal somatomotor) to highest (transmodal association in mice, rats, and humans, or visual cortex in marmosets) mean PG position. Relative time lags from the principal propagation profile were averaged across cortical vertices (or voxels) within each functional network. In the resulting group-level network recruitment sequence, lower network-level mean lags reflected earlier recruitment of that network, whereas higher mean lags reflected later recruitment of that network.

### Spatial permutation analysis of propagation–hierarchy alignment

Because neighboring brain regions share smooth, spatially autocorrelated signals, standard parametric tests overestimate the statistical significance of spatial correlations. We therefore evaluated Pearson correlations between principal propagation profiles and PGs using spin tests^73^. The tests were applied across awake species (Fig. 2a), across states of consciousness in mice and humans (Fig. 3a, b, f), and to propagation profiles and PGs spatially residualized for motion-explained variance across species and states (Figs. S4–S6).

For humans and marmosets, n = 10,000 uniformly random rotations of the spherical cortical surface were generated for each species and cohort using the ‘SpinPermutations’ class in BrainSpace (v0.1.22; FreeSurfer spherical algorithm)^73,74^. For Dataset 6, which was analyzed in volumetric MNI152 space, the group-level PG and propagation-profile maps were first projected onto the standard cortical surface using Ciftify^64^, and the spatial correlation and spin test were computed across cortical vertices on the surface. Rotations of the left and right hemispheres were mirrored across the midline to preserve interhemispheric symmetry, and each target vertex was assigned the value of the nearest rotated cortical vertex within the same hemisphere.

Because no well-established spherical surface meshes exist for rodent cortex, mouse and rat maps were tested in standard template volumetric space with an adapted spin procedure that approximates each hemisphere by an ellipsoid and matches voxels by spherical direction and relative radial position. Specifically, the two hemispheres were separated at the midsagittal plane, and right-hemisphere voxel coordinates were reflected across the midline into left-hemisphere space so that applying the same rotation produced mirror-coupled hemispheric spins. With the centroid of the left-hemisphere mask as the origin, voxel coordinates were expressed along the mask’s three principal axes, divided by the corresponding half-lengths and converted to spherical coordinates. The unit direction gave each voxel’s position on the sphere, and the radial coordinate was rescaled to a relative radial position, from 0 for the voxel closest to the centroid to 1 for the farthest. Under each of n = 10,000 uniformly random rotations about this centroid, every target voxel was assigned the value of the rotated voxel in the same hemisphere that was nearest in spherical direction and relative radial position.

Because nearest-neighbor matching is not strictly one-to-one, rotating the propagation profile versus rotating the PG can yield slightly different null distributions. Each map pair was therefore tested in both rotation scenarios across the same n = 10,000 rotations. We first rotated the propagation profile while keeping the PG fixed, and then rotated the PG while keeping the propagation profile fixed. In each scenario, the two-sided *p* value was computed as *p* = (*k* + 1)/(*n* + 1), where *k* denotes the number of rotations satisfying |*r*_rotated_| ≥ |*r*_observed_|. The larger (more conservative) of the two scenario p values was retained as the spin *p* value (*p*_spin_).

### Motion variance control analysis

To quantify the residual contribution of head motion to preprocessed fMRI signal variance, we calculated the coefficient of determination (*R*^2^) between framewise displacement (FD) and preprocessed cortical fMRI time series for each individual. For mice and marmosets, FD was calculated as the sum of absolute changes in the six rigid-body motion parameters between consecutive fMRI volumes^42^, with translations expressed in millimeters and angular changes converted from radians to millimeters using a radius of 3 mm in mice and 15 mm in marmosets. For rats, we used the FD time series provided with the source dataset, computed using the same formula with a 5-mm radius^45^. For humans, we used the DPABI-derived FD time series (computed with a 50-mm radius) for the propofol anesthesia cohort and AFNI’s Euclidean norm (enorm) of frame-to-frame changes in the six motion parameters for the all-night sleep cohort. Each framewise motion time series was entered as a regressor in a linear design matrix with an intercept term. At each cortical vertex (or voxel), *R*^2^ values were estimated using robust linear regression with a bisquare weighting function to reduce outlier influence, falling back to ordinary least squares if robust estimation failed to converge; vertices (or voxels) with near-constant signals (variance less than 10^−6^) were excluded. The resulting *R*^2^ maps quantified the proportion of residual temporal variance in each preprocessed cortical time series explained by framewise head motion.

Group-level mean *R*^2^ maps were then computed for each species and state of consciousness to evaluate their spatial relationship to propagation dynamics. Specifically, spatial Pearson correlation was calculated between the multi-second wave propagation profile and the corresponding group-mean *R*^2^ map. To control for potential motion effects, the propagation profile was spatially residualized with respect to the demeaned group-mean *R*^2^ values using linear regression. The residualized profile was then correlated with the original *R*^2^ map to verify that linear spatial dependence on motion-explained variance was removed. In parallel, the PG was also spatially residualized with respect to the demeaned group-mean *R*^2^ values, and spatial correspondence between the residualized propagation profile and residualized PG was evaluated across species and states using Pearson’s r and the spin test described above (see *Spatial permutation analysis of propagation-hierarchy alignment*).

### Event-level propagation direction and temporal occupancy

To characterize individual propagation events along the PG, cortical vertices (or voxels) were ordered by their PG values and divided into 70 bins containing approximately equal numbers of vertices (or voxels). Preprocessed BOLD signals were averaged within each bin, producing a time–position map of fMRI activity along the PG. Candidate events were defined as intervals between consecutive troughs of the global mean signal, as described above. Within each candidate event, the peak lag of each bin was calculated as the difference between its local maximum peak time (selecting the highest-amplitude peak if multiple peaks occurred) and the global signal peak time. Events were retained when the global peak amplitude was positive and valid peak lags were present in at least 80% of bins. For each retained event, we computed the time–position Pearson correlation between bin number (1 to 70, ordered from low to high PG values) and peak lag to quantify the linear progression of peak timing along the PG.

To classify event directionality and ensure that observed propagation was specific to the PG rather than simple anatomical axes or spatial autocorrelation, we constructed a pooled null distribution of time–position correlations using three control reference maps: (1) an anatomical anterior–posterior map defined by assigning increasing gradient values along the posterior-to-anterior axis; (2) an anatomical dorsal–ventral map defined by assigning increasing gradient values along the ventral-to-dorsal axis; and (3) a topology-preserving spatial null map generated by random spatial rotations (on primate cortical surfaces) or spatial-autocorrelation-preserving permutations (in rodent standard template volumetric space) that randomized the anatomical alignment of the PG. Each control map was partitioned into 70 equal-sized bins and analyzed across candidate events identically to the empirical PG, and the resulting time–position correlations were pooled across all three control references to form the null distribution^3^.

A retained candidate event was classified as a significant hierarchy-aligned propagation event if its time–position correlation magnitude exceeded 1.44 standard deviations (SD) of this pooled null distribution (corresponding to a two-sided 85% confidence threshold). Specifically, events with correlations exceeding +1.44 SD were classified as bottom-up propagation (traveling from lower toward higher PG values), whereas those below −1.44 SD were classified as top-down propagation (traveling from higher toward lower PG values). The total temporal occupancy of each direction was calculated as the sum of the durations of all significant bottom-up or top-down segments divided by the total scan duration.

### Spatiotemporal visualization of propagation

To visualize multi-second wave propagation across the cortex, we generated averaged spatiotemporal BOLD maps for each species and state of consciousness. Using the run-standardized (z-scored) preprocessed BOLD time series (expressed in units of standard deviations) at each cortical vertex (or voxel), each significant hierarchy-aligned propagation event was centered on the local peak of the global signal (defined as t = 0 s). To capture the spatial progression of activity across the cortex, we extracted symmetrical temporal windows of ±2 TRs around t = 0 s from the continuous time series (±4 TRs, corresponding to ±4 s, in rats). Bottom-up and top-down events were averaged separately. The resulting time-resolved spatial maps illustrate average cortical activity relative to the global peak, showing where waves of each direction initiate at negative time lags, their progression across the cortical hierarchy, and where they terminate at positive time lags.

### ECoG multi-second wave propagation profile analysis and comparison with fMRI

To characterize multi-second propagation of neural activity across electrophysiological frequency bands, we computed band-power wave propagation profiles using a time lag analysis adapted for discrete electrode sampling across the 27 ECoG–fMRI sessions from 14 mice in Dataset 1 (prior to fMRI slice-tSNR exclusions, which applied only to fMRI data). The remaining 10 mice of LFP-fMRI sessions were excluded because of insufficient LFP coverage. For each frequency band (delta, 1–4 Hz; theta, 5–8 Hz; alpha, 9–15 Hz; beta, 17–32 Hz; and gamma, 42–95 Hz) and each state of consciousness (wakefulness, NREM sleep and REM sleep), the global signal was calculated as the average standardized, low-pass-filtered band-power envelope across all valid cortical electrodes. Continuous band-power time courses were segmented into discrete candidate events between consecutive troughs of the ECoG global signal, retaining segments with a positive global peak amplitude. Within each segment, the relative time lag of each electrode was calculated as the difference between its local peak time (selecting the highest-amplitude positive peak when multiple local peaks occurred) and the ECoG global signal peak time.

To ensure robust profile estimation, analysis was restricted to segments retaining valid positive local peaks in at least 11 of the 14 active cortical electrodes (∼79%), corresponding to the electrodes 2–8 and 10–16 after excluding reference and non-cortical electrodes 1 and 9 (Fig. 3c). Within retained segments, electrodes lacking a valid positive peak were interpolated using the mean time lag of their three nearest spatial neighbors. To verify that spatial correspondence did not depend on channel interpolation, a sensitivity analysis without channel interpolation was also performed (Fig. S12).

For each frequency band and state of consciousness, time lag vectors from all retained segments were concatenated into an electrode-by-event lag matrix, and SVD was applied to extract the first left singular vector as the principal ECoG propagation profile.

To compare with fMRI, each ECoG propagation profile was polarity-standardized and re-referenced using the same unimodal-to-transmodal logic applied to the fMRI maps. Specifically, profiles were oriented using electrode 3 (secondary motor cortex, SMN) and electrode 5 (agranular retrosplenial cortex, DMN; Fig. 3c): if the lag value at electrode 3 exceeded that at electrode 5, the profile was multiplied by −1 so that unimodal motor cortex preceded transmodal retrosplenial cortex. The mean value across all eight SMN electrodes (electrodes 3, 4, 6, 7, 11, 12, 14 and 15) was then subtracted from the profile. Consequently, negative values indicate earlier activity, and positive values indicate later activity than the SMN.

To quantify correspondence between ECoG propagation and the cortical hierarchy, we compared each state- and frequency-specific ECoG propagation profile with the corresponding state-specific fMRI-derived PG. For each of the 14 ECoG electrodes, a matching cortical region of interest (ROI) was defined on the standard mouse fMRI template^43,53^. The PG score for each electrode was calculated as the average PG value of the fMRI voxels within its corresponding ROI. Spatial similarity between each frequency-specific ECoG propagation profile and the fMRI-derived PG across the 14 electrode ROIs was then quantified using Pearson correlation.

### Cortical and frequency-specific deviation analysis

While whole-cortex correlations between cortical hierarchy and propagation profile summarize global hierarchical alignment, they do not reveal which specific brain regions diverge from the alignment across species or states of consciousness. To map regional departures, we fitted an ordinary least squares linear regression of vertex-wise (for primates) or voxelwise (for rodents) propagation-profile values on the corresponding PG scores within each species and state of consciousness. Local deviation was defined as the unsigned perpendicular Euclidean distance from each cortical vertex or voxel to the fitted line in the unnormalized two-dimensional space of PG scores and propagation-profile values, expressed in arbitrary units (a.u.). Larger distances identify cortical regions whose propagation timing departs locally from the global hierarchy–propagation relationship.

Similarly, to localize regional discrepancies between electrophysiological and hemodynamic wave timing across frequency bands in the simultaneous mouse ECoG–fMRI data, we quantified frequency-specific spatial deviations between ECoG-derived and fMRI-derived propagation profiles across the 14 cortical electrode ROIs. For each state of consciousness and frequency band, we fitted an ordinary least squares linear regression of ECoG propagation-profile values on the corresponding fMRI propagation-profile values. Electrode-level deviation was defined as the unsigned perpendicular Euclidean distance to the fitted line in this unnormalized two-dimensional space (a.u.), with larger distances identifying specific cortical sites that drive local mismatch between the two modalities.

### Propagation speed and cortical traversal time

To estimate cortical distance and propagation speed across species, geodesic distances were computed in the left hemisphere within standard anatomical spaces.

Because rodent datasets lacked standard cortical surface meshes, we implemented a voxel-based pial-surface extraction pipeline in each species’ standard template space, assigning left-hemisphere voxels by their x-coordinate relative to the midline. To extract the cortical surface shell, we applied (a) morphological closing to the brain mask to eliminate single-voxel leaks, (b) border-connected component analysis to isolate the external background, (c) dilation to capture the cortical interface, and (d) morphological thinning to generate a single-voxel shell. The largest connected component was retained and manually verified against the pial surface. A surface graph was constructed in which nodes represented surface voxels and edges connected 26-neighborhood voxels weighted by Euclidean distance, and shortest-path distances were computed using Dijkstra’s algorithm to approximate cortical geodesic distances.

For marmosets, analyses were carried out in standard CIFTI grayordinate space, and pairwise cortical geodesic distances were computed on the left-hemisphere template cortical surface mesh using Connectome Workbench (wb_command -surface-geodesic-distance-all-to-all).

From these pairwise geodesic distances in rodents and marmosets, a species-specific template geodesic distance (*D_geo_*) spanning the cortical PG trajectory was determined as the shortest-path geodesic distance between two manually selected anchor sites located near the minimum and maximum extremes of the group-level PG (9.5 mm for mice, 15 mm for rats and 25 mm for marmosets). For humans, *D_geo_* was set to a standard template geodesic distance of 80 mm spanning the cortical PG trajectory, based on prior work^8^. Each species-specific *D_geo_* was applied uniformly to all individuals within that species. For each significant hierarchy-aligned event, multi-second wave traversal time and propagation speed were calculated as:

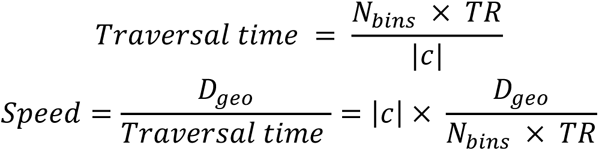

Here, traversal time (in seconds) measures the fitted temporal lag across the 70 PG bins used for speed estimation; *N_bins_* = 70 is the total number of PG position bins; TR is the repetition time in seconds; *D_geo_* is in millimeters; and c (in bins per TR) is the linear regression slope obtained by regressing PG bin number (dependent variable) on peak lag (independent variable, expressed in units of TR).

### Allometric scaling and covariate analyses of wave speed

To quantify brain size for allometric scaling analyses across awake mice (Dataset 1), rats (Dataset 3), marmosets (Dataset 4) and humans (Datasets 5–8), high-resolution T1- or T2-weighted anatomical images were processed to measure brain volume individually. For the awake mice, rats, and marmosets, skull stripping was performed using the Brain Extraction Net (BEN v0.2)^75^, followed by visual inspection and manual mask refinement. Brain volume of these animals was calculated by multiplying the total count of in-mask brain voxels by the voxel volume. For awake humans, brain volume was calculated using FreeSurfer (v6.0.0).

Segment-level multi-second wave speeds were first averaged within each individual across awake recordings. Individual mean speeds and brain volumes were natural-log transformed and averaged within each species, yielding four species-level observations. We fitted an ordinary least-squares (OLS) linear regression model with species-mean natural-log wave speed as the response and species-mean natural-log brain volume as the predictor, treating species as the independent statistical unit (n = 4; R v4.5.1).

To verify that the cross-species power-law relationship was not disproportionately driven by any one species, one species was omitted at a time and the OLS model was refitted to the remaining three species. We recorded the fitted slope, *R*^2^ and adjusted *R*^2^ for each refit, summarizing the four *R*^2^ values by their mean and range to assess single-species leverage and confirm whether consistent positive scaling persisted across subsets.

To separate between-species brain-volume speed scaling from within-species individual variation and acquisition or preprocessing covariates, we fitted linear mixed-effects (LME) models to individual-level natural-log wave speed using the lme4 (1.1.37) and lmerTest (3.1.3) packages in R. Natural-log brain volume was decomposed into each species’ mean 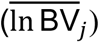 and each individual’s deviation from its species mean (Δ ln BV*_ij_* = ln BV*_ij_* − 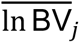), allowing between-species and within-species associations to be estimated independently.

To account for methodological variation across datasets, we evaluated the technical covariates listed in Table 1: continuous predictors for voxel volume (spatial resolution) and repetition time (temporal sampling rate), and categorical indicators for EPI distortion correction, physiological noise regression, tissue nuisance regression strategy and processing space (volumetric versus surface). Prior to covariate adjustment, pairwise collinearity among predictors was assessed: Covariates exceeding a correlation threshold of |r| > 0.7 with species-mean log brain volume or other predictors were flagged and evaluated in separate covariate-adjusted sensitivity models to ensure model stability. Each LME model took the form:

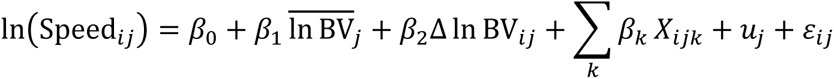

where Speed*_ij_* is the wave speed for individual i in species j, *X_ijk_* denotes the included technical covariate(s), 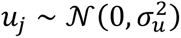 is a species-level random intercept capturing residual between-species heterogeneity, and *ε_ij_* is the individual-level residual error. Statistical significance of fixed effects was evaluated using two-sided t-tests with Satterthwaite’s approximation for degrees of freedom.

### Cross-species analysis of cortical traversal time

To test whether awake cortical traversal time differs across species, individual traversal times (in seconds) were compared across species using Welch’s one-way ANOVA, followed by six two-sided independent-samples Welch’s *t*-tests with Holm correction. To quantify how observed traversal time varies with brain volume across species, the species-level geometric means of individual traversal time and brain volume were calculated, and an ordinary least-squares (OLS) regression was fitted to their natural logarithms, with equal weight given to each of the four species. Finally, to illustrate for theoretical comparison how traversal time would increase with brain volume if wave speed remained fixed across species rather than scaling allometrically, we constructed a species-invariant speed baseline anchored to mice: a mouse-anchored speed was defined as the mouse template geodesic distance divided by the mouse geometric mean traversal time, and each species’ template geodesic distance was divided by this nominal speed to obtain its theoretical comparison traversal time. The same equally weighted OLS log–log regression was then fitted to these four theoretical values.

### Statistical analysis of directional wave speeds

To evaluate bottom-up and top-down directional asymmetries in multi-second wave speed, significant hierarchy-aligned propagation events during wakefulness were grouped into bottom-up and top-down directions based on their time–position correlations relative to the pooled null distribution (see *Event-level propagation direction and temporal occupancy*). Because of unequal sample sizes and variances across bottom-up and top-down events, homoscedasticity assumptions were not met. Therefore, two-sided unpaired two-sample Welch’s *t*-tests were used to test whether mean propagation speeds differed between bottom-up and top-down propagation across events within each species.

### Phylogenetic analysis of multi-second wave speed and long-range connectivity

To probe a potential wiring mechanism underlying allometric speed scaling, we tested whether faster wave propagation in larger brains is associated with a greater relative weighting of functional connectivity toward long cortical distances. For this purpose, we defined the long-range connectivity index (LRI) as the connectivity-weighted mean of cortical geodesic distance ranks within the left hemisphere. For all unique node pairs (*i* < *j*) in each species’ group-mean left-hemisphere functional connectivity matrix, we retained positive connectivity weights (*w_ij_* = max(FC*_ij_*, 0)) and their corresponding geodesic distances (*d_ij_*). To normalize distances across species with different brain sizes, physical distances were converted into percentile ranks (*u_ij_*) ranging from 0 (shortest distance) to 1 (longest distance), and LRI was computed as the weighted average of these ranks:

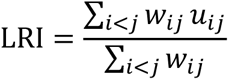

Across all four species, LRI was computed at the voxel or vertex level without anatomical or functional parcellation: nodes (i, j) corresponded to individual left-hemisphere voxels on the extracted cortical surface shell in mice and rats and to individual left-hemisphere cortical surface vertices in marmosets and humans. Group-mean left-hemisphere functional connectivity matrices were derived from the primary awake recordings of each species (Datasets 1, 3 and 4 for mice, rats and marmosets, and awake segments of the human all-night sleep EEG–fMRI cohort, Dataset 5). Pairwise geodesic distances (d_ij_) were obtained as described above (see *Propagation speed and cortical traversal time*) for mice, rats, and marmosets, and were computed for humans using Connectome Workbench (wb_command -surface-geodesic-distance-all-to-all) on the left-hemisphere HCP S1200 group-average midthickness surface (MSMAll, 32k_fs_LR).

To test whether cross-species variation in long-range connectivity accounted for differences in awake propagation speed while controlling for shared evolutionary history, we evaluated the association between untransformed species-mean multi-second wave speed and species-level LRI across awake cohorts using phylogenetic generalized least squares (PGLS)^23,24^ across all four species (*n* = 4: mouse, *Mus musculus*; rat, *Rattus norvegicus*; marmoset, *Callithrix jacchus*; and human, *Homo sapiens*). Branch lengths were derived from a time-calibrated ultrametric phylogeny obtained from TimeTree (https://timetree.org/). We fitted species-mean wave speed as the response and species-level LRI as the predictor using the ape (v5.8.1) and caper (v1.0.4) packages in R (v4.5.1), with Pagel’s *λ* estimated by maximum likelihood. The PGLS slope and a two-sided p value were calculated to assess how mean wave speed varied with the long-range connectivity index across the four species while accounting for their shared ancestry.

### Statistical analysis of state-dependent wave speeds

To determine whether propagation speed shifted across states of consciousness within a species, we fitted separate LME models for mice (Datasets 1 and 2), human sleep (Dataset 5) and human propofol anesthesia (Dataset 6). This mixed-effects framework accounted for the hierarchical, repeated-measures structure of the recordings, in which multiple propagation events were detected across scanning sessions within the same individuals.

In each model, state of consciousness was entered as a categorical fixed effect with wakefulness set as the reference level to quantify state-dependent speed differences directly. To account for inter-individual baseline speed differences and session-to-session variability, random intercepts were included for individual identity and for scanning sessions nested within individuals:

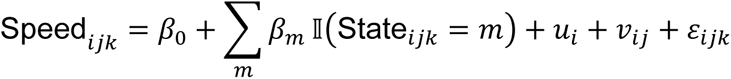

Here, Speed*_ijk_* denotes the propagation speed of the *k*-th hierarchy-aligned event from the *j*-th session of the *i*-th individual; *β*_0_ is the fixed-effect intercept; *β_m_* is the fixed-effect contrast for non-awake state *m* relative to wakefulness, where I(State*_ijk_* = *m*) is an indicator variable; *u_i_* and *v_ij_* are random intercepts for individual *i* and nested session *j*, respectively; and *ε_ijk_* is the event-level residual error. Models were fitted in R using lme4 (1.1.37) and lmerTest (3.1.3), with two-sided significance evaluated via Satterthwaite’s approximation for degrees of freedom.

For within-individual state datasets, namely Dataset 1 (mouse wakefulness, NREM and REM sleep), Dataset 5 (human wakefulness, NREM stages N1, N2 and N3 and REM sleep) and Dataset 6 (human wakefulness and deep propofol anesthesia), these random intercepts accounted for within-individual and within-session baseline variation. For mouse dexmedetomidine anesthesia, events from the independent dexmedetomidine cohort (Dataset 2) were modeled alongside the mouse wakefulness and sleep cohort (Dataset 1) within the same LME framework, estimating the between-cohort contrast relative to wakefulness while accounting for individual- and session-level random intercepts. Here, *v_ij_* was dropped for Dataset 2 due to only one scan per individual in this dataset.

## Data Availability

All raw neuroimaging datasets analyzed in this study are publicly available from the following repositories:

- Dataset 1 (Mouse wakefulness and sleep resting-state ECoG–fMRI data): Brain Science Data Center, Chinese Academy of Sciences (https://doi.org/10.12412/BSDC.1668502646.20001).
- Dataset 2 (Resting-state fMRI data of dexmedetomidine-anesthetized mice): Brain Science Data Center, Chinese Academy of Sciences (https://doi.org/10.12412/BSDC.1791857285.20001).
- Dataset 3 (Resting-state fMRI data of awake rats): NITRC “Rat rsfMRI” dataset (https://www.nitrc.org/projects/rat_rsfmri).
- Dataset 4 (Resting-state fMRI data of awake marmosets): Marmoset Brain Mapping Project (http://www.marmosetbrainmapping.org/).
- Dataset 5 (Human all-night sleep EEG-fMRI data): OpenNeuro dataset ds005127 (https://openneuro.org/datasets/ds005127).
- Dataset 6 (Resting-state fMRI data of humans during wakefulness and propofol-induced deep anesthesia): OpenNeuro dataset ds003171 (https://openneuro.org/datasets/ds003171).
- Dataset 7 (Human sleep resting-state EEG–fMRI data): OpenNeuro dataset ds003768 (https://openneuro.org/datasets/ds003768).
- Dataset 8 (Human Connectome Project–Young Adult, 7.0 T resting-state fMRI data): Human Connectome Project, accessible upon registration and acceptance of standard Open Access Data Use Terms (https://www.humanconnectome.org/).

Derived cross-species functional network maps for mice, rats and marmosets generated in this study have been deposited in the Brain Science Data Center repository (https://doi.org/10.12412/BSDC.1791856966.50001).

## Code Availability

Custom analysis scripts used in this study are publicly available through the Brain Science Data Center repository (https://doi.org/10.12412/BSDC.1791856966.50001).

## Acknowledgments

This work was supported in part by funding from the Natural Science Foundation of Shanghai (24ZR1451500, Z.M.), Shanghai Scientific Instruments and Chemical Reagents Project (24142201100, Z.M.), and the startup grant from ShanghaiTech University (Z.M.). Additionally, this research was supported in part by the Intramural Research Program of the National Institutes of Health (NIH). The contributions of the NIH author(s) were made as part of their official duties as NIH federal employees, are in compliance with agency policy requirements, and are considered Works of the United States Government. However, the findings and conclusions presented in this paper are those of the author(s) and do not necessarily reflect the views of the NIH or the U.S. Department of Health and Human Services. The HCP-Young Adult data were provided (in part) by the HCP, WU-Minn Consortium (PIs: David Van Essen and Kamil Ugurbil; 1U54MH091657) funded by 16 NIH Institutes and Centers that support the NIH Blueprint for Neuroscience Research; and by the McDonnell Center for Systems Neuroscience at Washington University. This work used the high-performance computing platform at ShanghaiTech University.

## Author contributions

D.P., J.H.D., Z.L. and Z.M. designed the study; G.J.T. designed and constructed the small animal MRI platform at ShanghaiTech University; Y.Q., N.Y., Q.C., R.W. and Z.M. performed the analyses; Y.Q., N.Y., Q.C. and Z.M. drafted the manuscript; Z.M. supervised the study; and all authors revised the manuscript.

