## Supplementary Information: Figures S1 to S14; Table S1. for "Multi-second cortical waves maintain hierarchical alignment across species and consciousness states with speed scaling allometrically"

*Corresponding authors:

Jeff H. Duyn (jeff.duyn@nih.gov)

Zhifeng Liang (zliang@ion.ac.cn)

Zhiwei Ma (zma.qualia@gmail.com)


This file includes:


Figures S1 to S14: page 2 – 19
Table S1: page 20

a Mouse Wave Propagation Profile

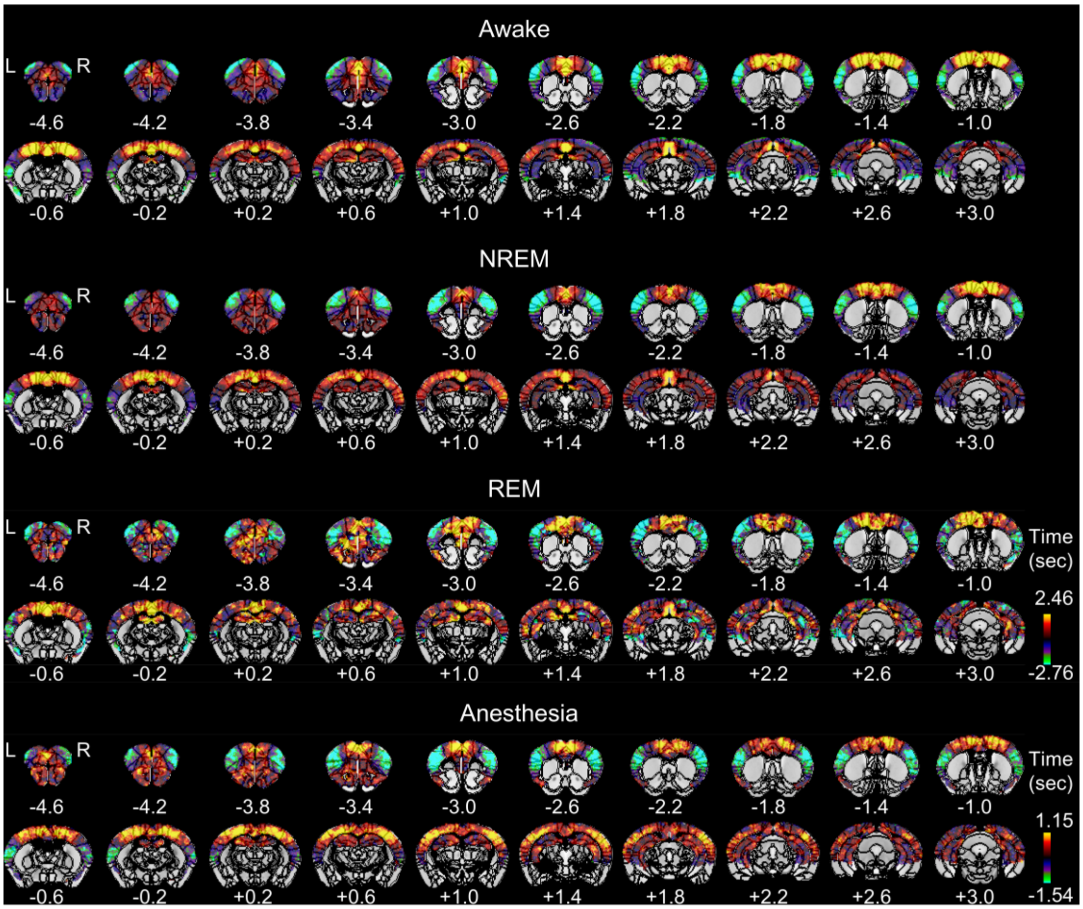



b Mouse Cortical Hierarchy

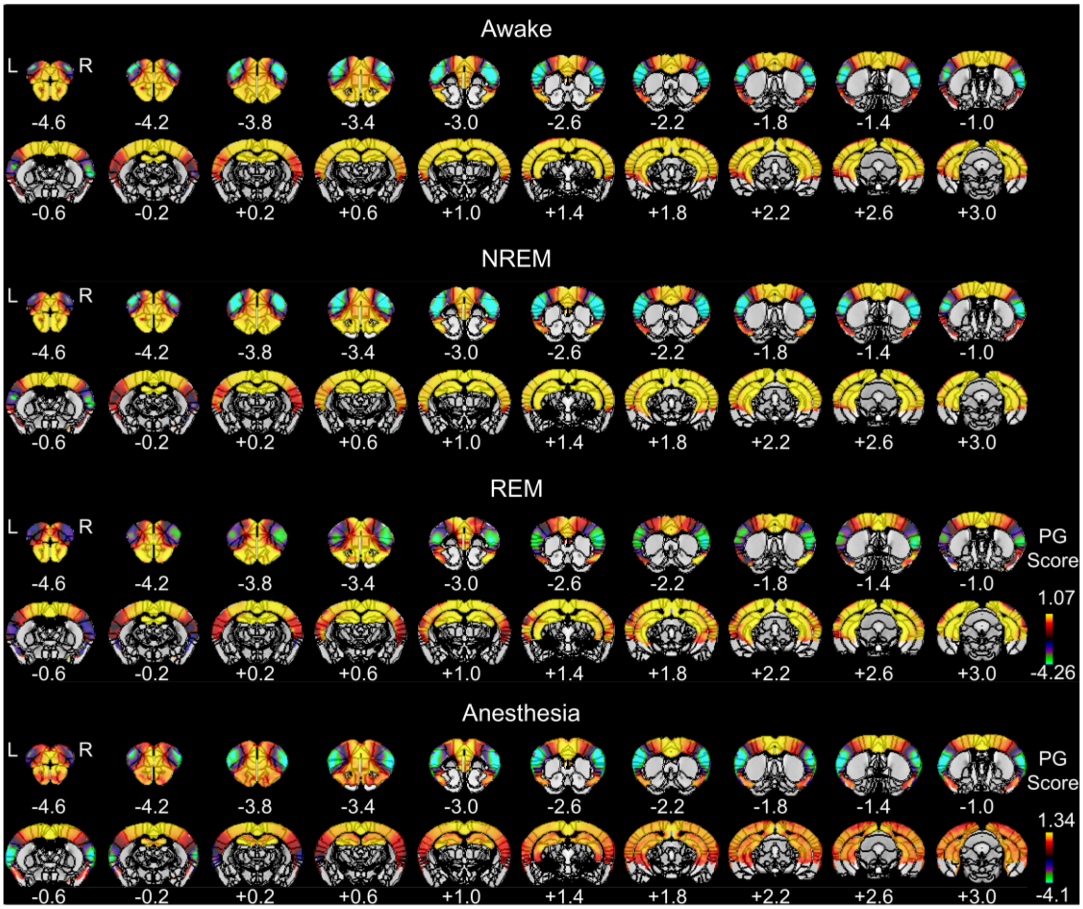

**Fig. S1. Volumetric visualization of multi-second wave propagation and cortical hierarchy in mice across states of consciousness. (a)** Principal multi-second wave propagation profiles displayed on coronal sections across four states: wakefulness, non-rapid eye movement (NREM) sleep, rapid eye movement (REM) sleep and dexmedetomidine anesthesia. These volumetric maps correspond to the cortical surface renderings shown in Fig. 3a. The color scale indicates relative time lag referenced to the global signal peak, where cool colors (blue/purple) denote earlier relative activation and warm colors (red/yellow) denote later relative activation. **(b)** Principal functional connectivity gradients (PGs, as a measure of the cortical hierarchy) displayed on corresponding coronal sections across the same four states. The color scale represents PG values, distinguishing lower-hierarchy unimodal regions (cool colors) from higher-hierarchy transmodal regions (warm colors). In both panels, L and R denote the left and right hemispheres, respectively. Numbers below each slice indicate anterior–posterior distance from bregma (mm).

**Abbreviations:** NREM, non-rapid eye movement; REM, rapid eye movement; PG, principal functional connectivity gradient.

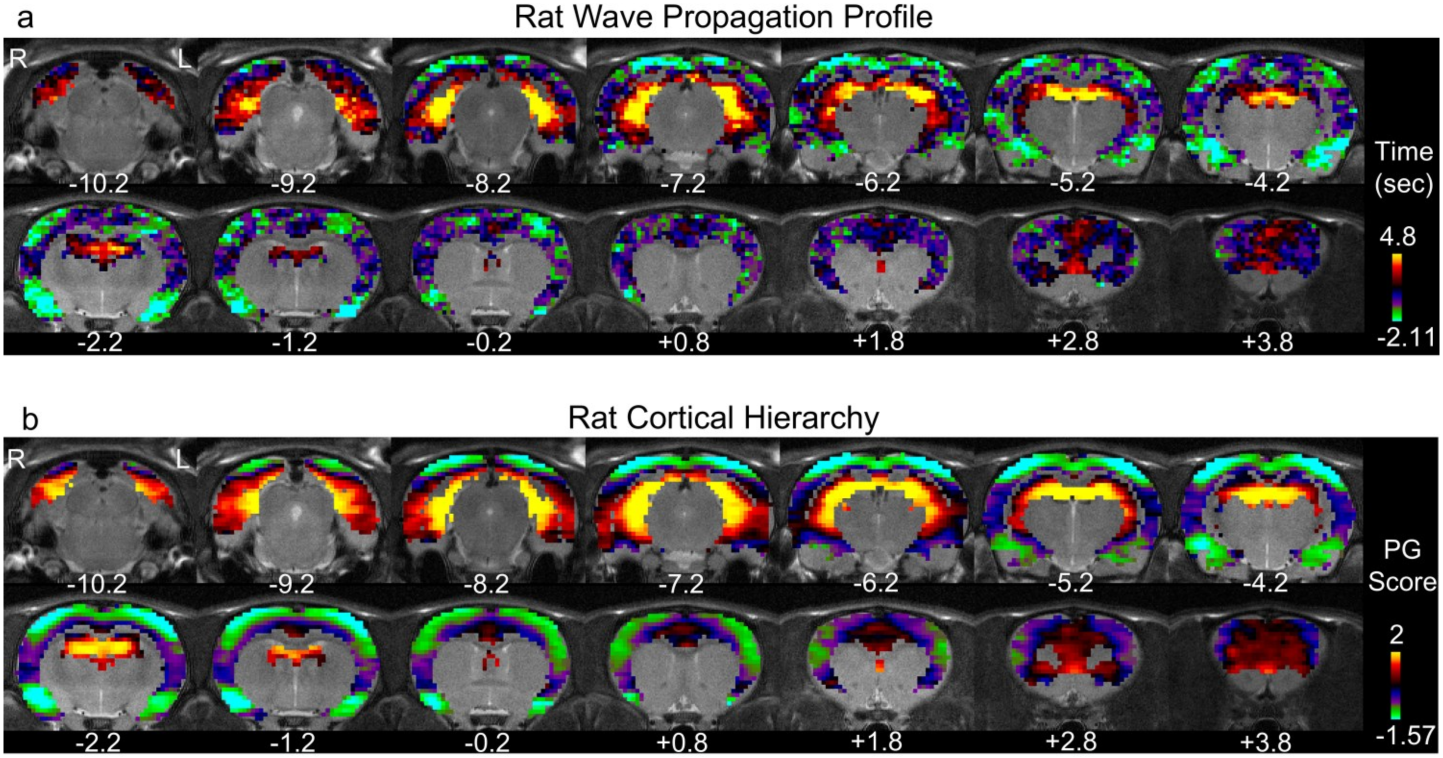


**Fig. S2. Volumetric visualization of multi-second wave propagation and cortical hierarchy in awake rats. (a)** Principal multi-second wave propagation profile displayed on coronal sections. The color scale indicates relative time lag, where cool colors (blue/green) represent earlier relative activation and warm colors (red/yellow) represent later relative activation. **(b)** Principal functional connectivity gradient (PG, as a measure of the cortical hierarchy) displayed on corresponding coronal sections. The color scale represents PG values, distinguishing lower-hierarchy unimodal regions (cool colors) from higher-hierarchy transmodal regions (warm colors). These volumetric maps complement the cortical surface renderings presented in Fig. 2a. In both panels, L and R denote the left and right hemispheres, respectively, and numbers below each slice indicate anterior–posterior distance from bregma (mm).

**Abbreviations:** PG, principal functional connectivity gradient.

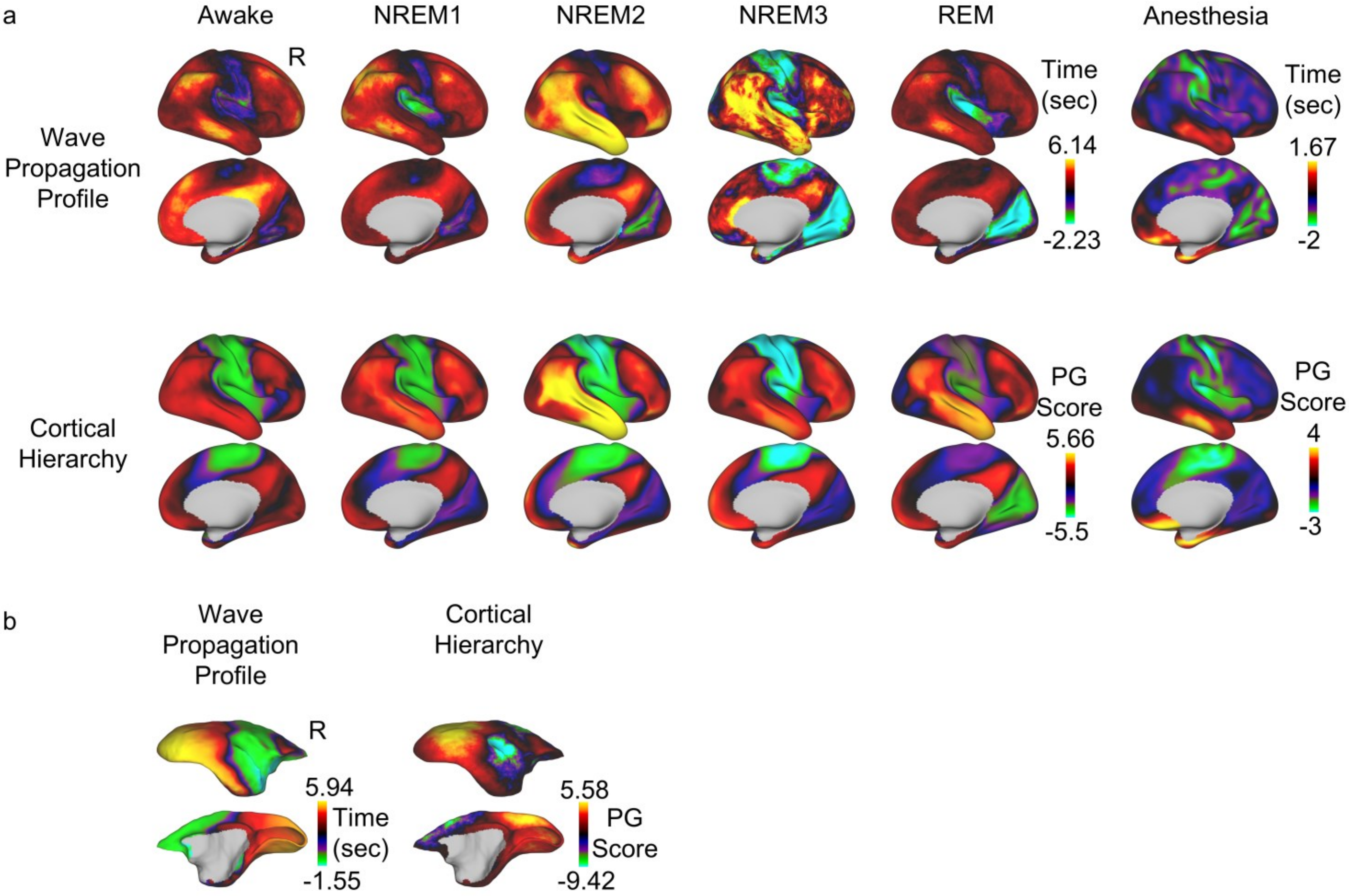


**Fig. S3. Right-hemisphere visualization of multi-second wave propagation and cortical hierarchy in humans and marmosets. (a)** Principal multi-second wave propagation profiles (top row) and principal functional connectivity gradients (PGs, bottom row) projected onto the right-hemisphere (R) surface for humans across six states of consciousness: wakefulness, NREM stages 1–3, REM sleep and propofol anesthesia. Color scales indicate relative time lag for propagation profiles and PG values for hierarchy maps, complementing the left-hemisphere results in Fig. 3b. **(b)** Principal multi-second wave propagation profile (left) and PG (right) projected onto the right-hemisphere (R) surface for awake marmosets, complementing the left-hemisphere results in Fig. 2a. In all panels, cool colors (blue/green) correspond to earlier relative activation or lower PG regions, whereas warm colors (red/yellow) correspond to later relative activation or higher PG regions.

**Abbreviations:** PG, principal functional connectivity gradient; NREM, non-rapid eye movement; REM, rapid eye movement.

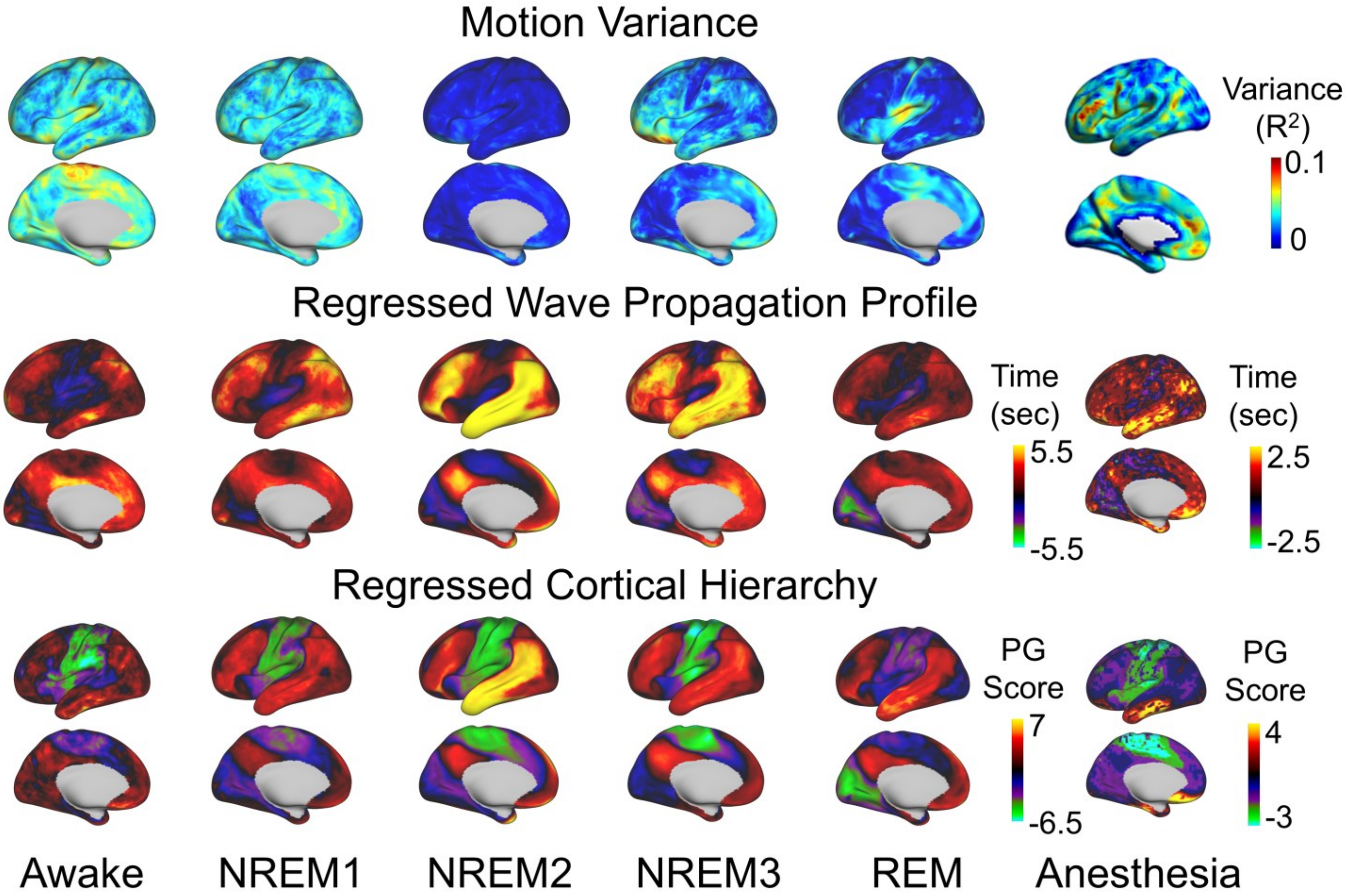


**Fig. S4. Effect of motion variance on propagation profiles and functional connectivity gradients in humans.** Cortical maps show the group-mean variance explained by head motion ($R^2$; top row), the propagation profile after spatially regressing out this motion-variance map (middle row), and the principal functional connectivity gradient (PG) after the same spatial regression (bottom row) across six human states of consciousness: wakefulness, NREM1, NREM2, NREM3, REM sleep, and propofol anesthesia. Residual maps retain the polarity of the corresponding original maps, with lower PG values in the somatomotor network (SMN) and higher values in the default mode network, and with the median residual time lag in the SMN set to zero. Pearson correlations (r) between the residual propagation profile and residual PG were 0.63 (wakefulness), 0.79 (NREM1), 0.91 (NREM2), 0.73 (NREM3), 0.76 (REM) and 0.70 (propofol anesthesia), calculated across cortical surface vertices prior to visualization. Two-sided spin tests, $p_{\text{spin}} = 0.0001$ for all six states.

**Abbreviations:** PG, principal functional connectivity gradient; NREM, non-rapid eye movement; REM, rapid eye movement; SMN, somatomotor network.

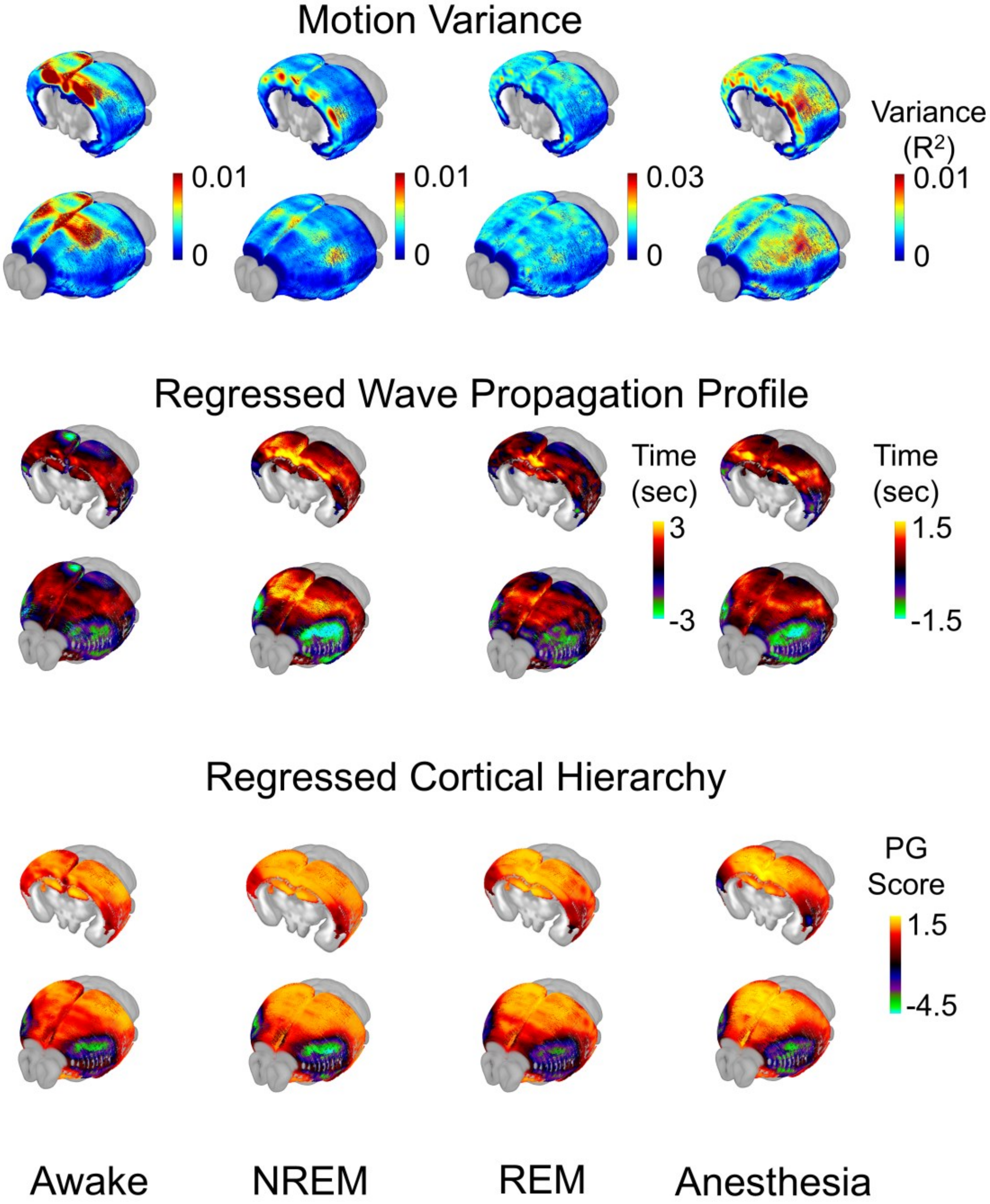


**Fig. S5. Effect of motion variance on propagation profiles and functional connectivity gradients in mice.** Cortical maps show the group-mean variance explained by head motion ($R^2$; top row), the propagation profile after spatially regressing out this motion-variance map (middle row), and the principal functional connectivity gradient (PG) after the same spatial regression (bottom row) across four states of consciousness: wakefulness, NREM sleep, REM sleep and dexmedetomidine anesthesia. Residual maps retain the polarity of the corresponding original maps, with lower PG values in the somatomotor network (SMN) and higher values in the default mode network, and with the median residual time lag in the SMN set to zero. Pearson correlations (r) between the residual propagation profile and residual PG were 0.63 (wakefulness, $p_{\text{spin}} = 0.0001$), 0.83 (NREM, $p_{\text{spin}} = 0.0002$), 0.58 (REM, $p_{\text{spin}} = 0.0008$) and 0.80 (dexmedetomidine anesthesia, $p_{\text{spin}} = 0.0002$; two-sided spin tests), calculated in standard template volumetric space prior to surface projection and rendering for visualization.

**Abbreviations:** PG, principal functional connectivity gradient; NREM, non-rapid eye movement; REM, rapid eye movement; SMN, somatomotor network.

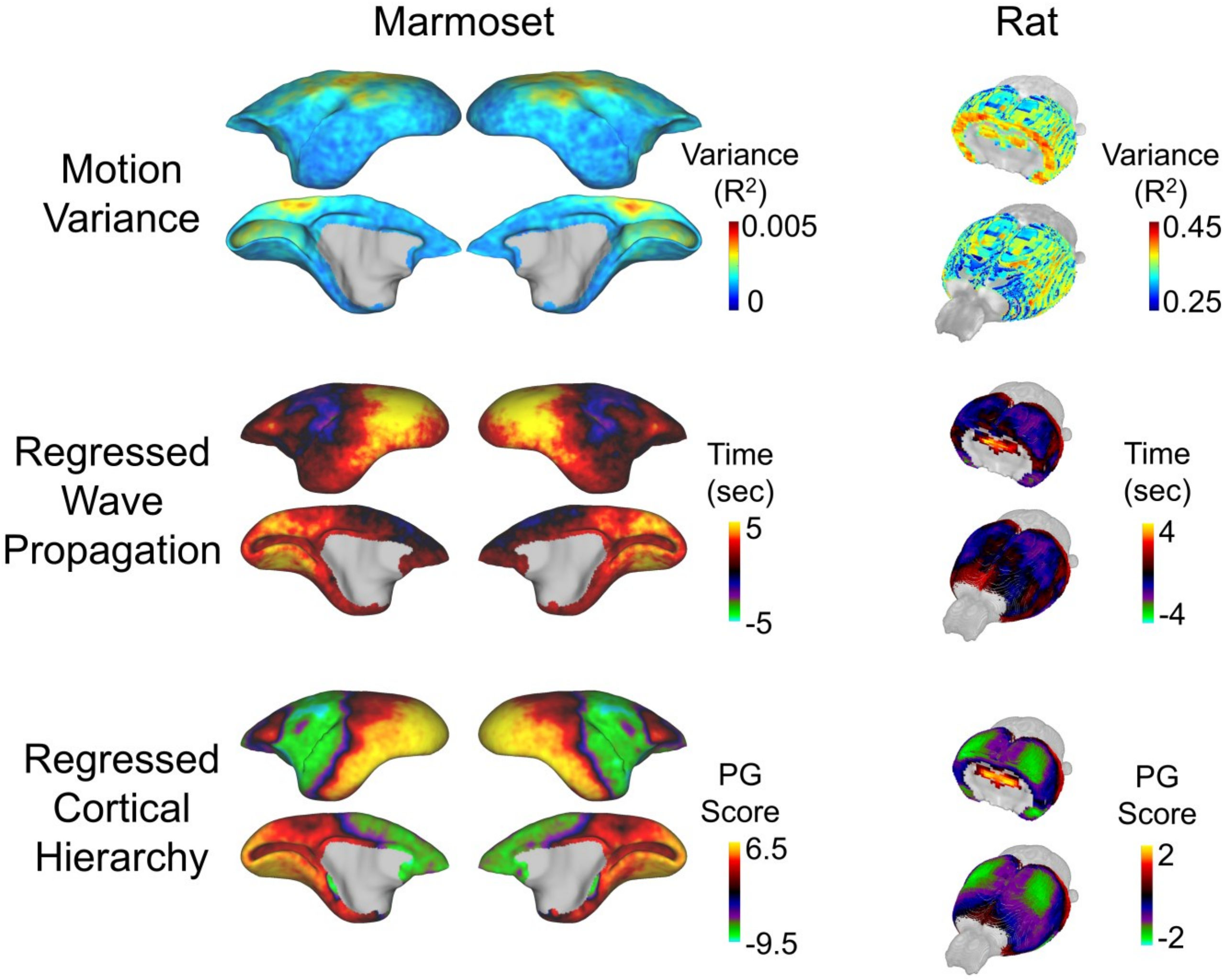


**Fig. S6. Effect of motion variance on propagation profiles and functional connectivity gradients in awake marmosets and rats.** Cortical maps show the group-mean variance explained by head motion ($R^2$; top row), the propagation profile after spatially regressing out this motion-variance map (middle row) and the principal functional connectivity gradient (PG) after the same spatial regression (bottom row) in awake marmosets (left column) and rats (right column). Residual maps retain the polarity of the corresponding original maps, with lower PG values in the somatomotor network (SMN) and higher values at the positive pole (visual cortex in marmosets and default mode network in rats), and with the median residual time lag in the SMN set to zero. Pearson correlations (r) between the residual propagation profile and residual PG were 0.87 in marmosets ($p_{\text{spin}} = 0.0001$) and 0.82 in rats ($p_{\text{spin}} = 0.0002$; two-sided spin tests), calculated on the template cortical surface in marmosets and in standard template volumetric space in rats prior to surface rendering for visualization.

**Abbreviations:** PG, principal functional connectivity gradient; SMN, somatomotor network.

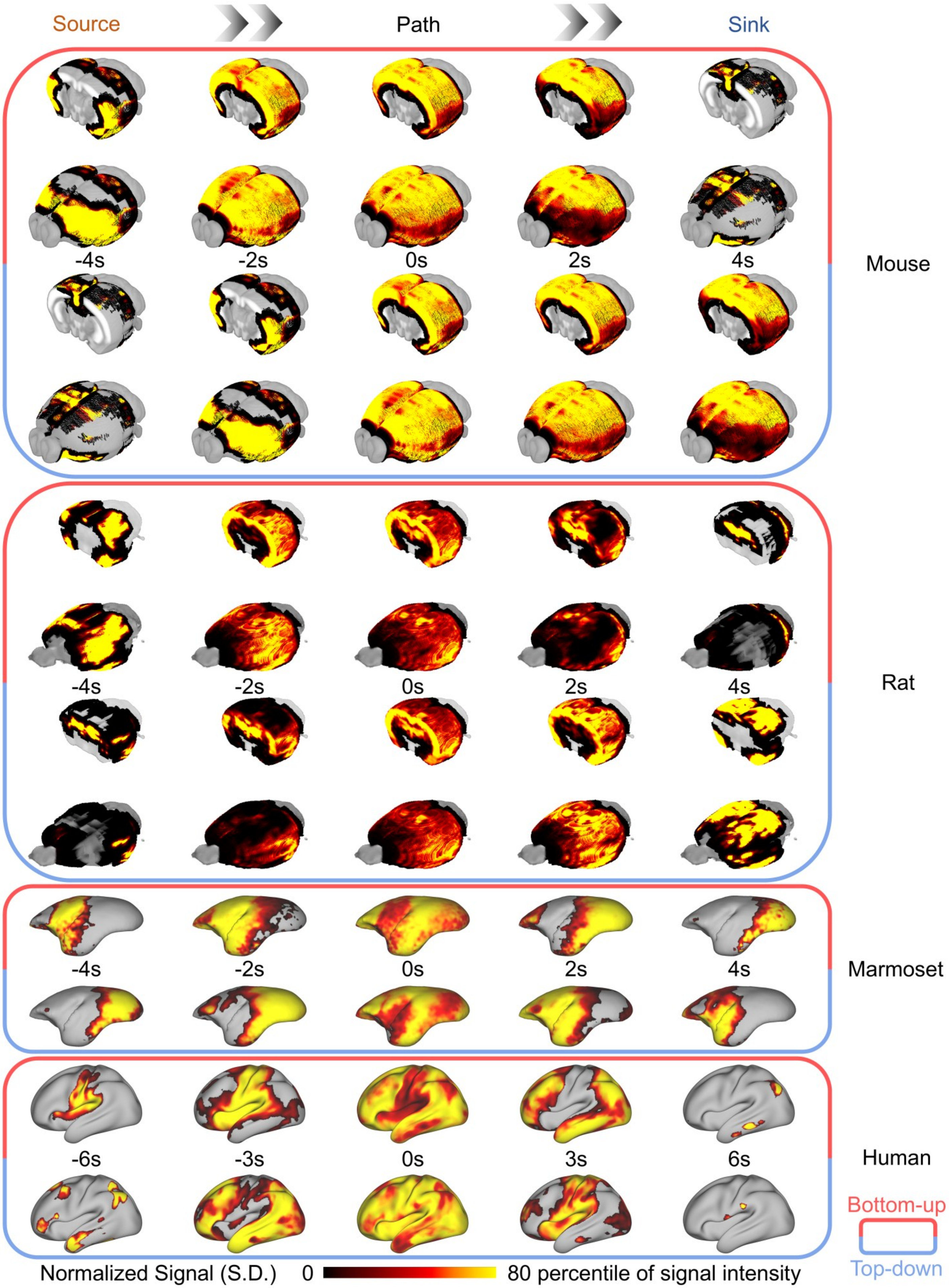

Source
Path
Sink
-4s
-2s
0s
2s
4s
Mouse
-4s
-2s
0s
2s
4s
Rat
-4s
-2s
0s
2s
4s
Marmoset
-6s
-3s
0s
3s
6s
Human
Bottom-up
Top-down
Normalized Signal (S.D.)
0
80 percentile of signal intensity

**Fig. S7. Spatiotemporal patterns of bottom-up and top-down multi-second waves across species.** Spatiotemporal visualization of average normalized blood-oxygenation-level-dependent (BOLD) signal intensity during hierarchy-aligned multi-second wave events in the awake state for mice, rats, marmosets and humans. For each species, the upper row (framed in red) illustrates bottom-up propagation and the lower row (framed in blue) illustrates top-down propagation. Zero seconds corresponds to the global signal peak. Columns display snapshots at specific time lags. The color scale represents normalized BOLD signal intensity (standard deviations, SD), from dark colors (low activity) to bright yellow (high activity). Bottom-up and top-down events exhibit spatially inverted propagation patterns, with activity emerging in earliest-activated regions (negative time lags), propagating along the cortical hierarchy and terminating in latest-activated regions (positive time lags).

**Abbreviations:** BOLD, blood-oxygenation-level-dependent; SD, standard deviation.

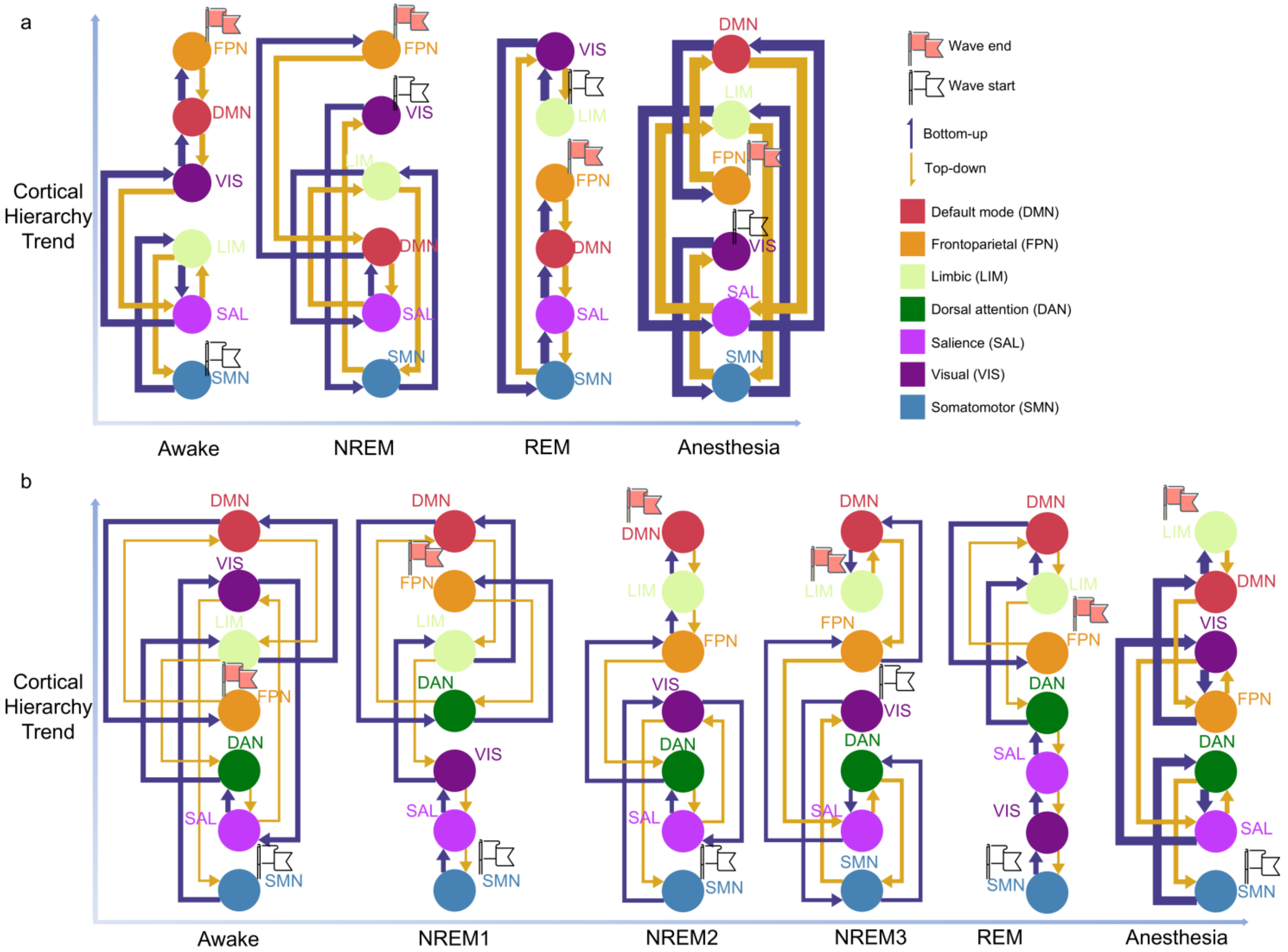


**Fig. S8. Network-level multi-second wave propagation trajectories across states of consciousness. (a)** Network-level propagation trajectories in mice across wakefulness, NREM sleep, REM sleep and dexmedetomidine anesthesia. Functional networks are ordered from low to high by mean principal functional connectivity gradient (PG) value. Purple and yellow arrows indicate bottom-up (toward higher PG) and top-down (toward lower PG) trajectories, respectively; arrow and line width scales with directional temporal occupancy. White and pink flags mark the earliest-recruited (wave start) and latest-recruited (wave end) networks, respectively. **(b)** Network-level propagation trajectories in humans across wakefulness, NREM stages 1–3, REM sleep and propofol anesthesia, illustrating state-dependent differences in network recruitment order. Arrow and line widths, colors and directions follow (a).

**Abbreviations:** NREM, non-rapid eye movement; REM, rapid eye movement; PG, principal functional connectivity gradient; SMN, somatomotor network; LIM, limbic network; SAL, salience network; VIS, visual network; DMN, default mode network; FPN, frontoparietal network; DAN, dorsal attention network.

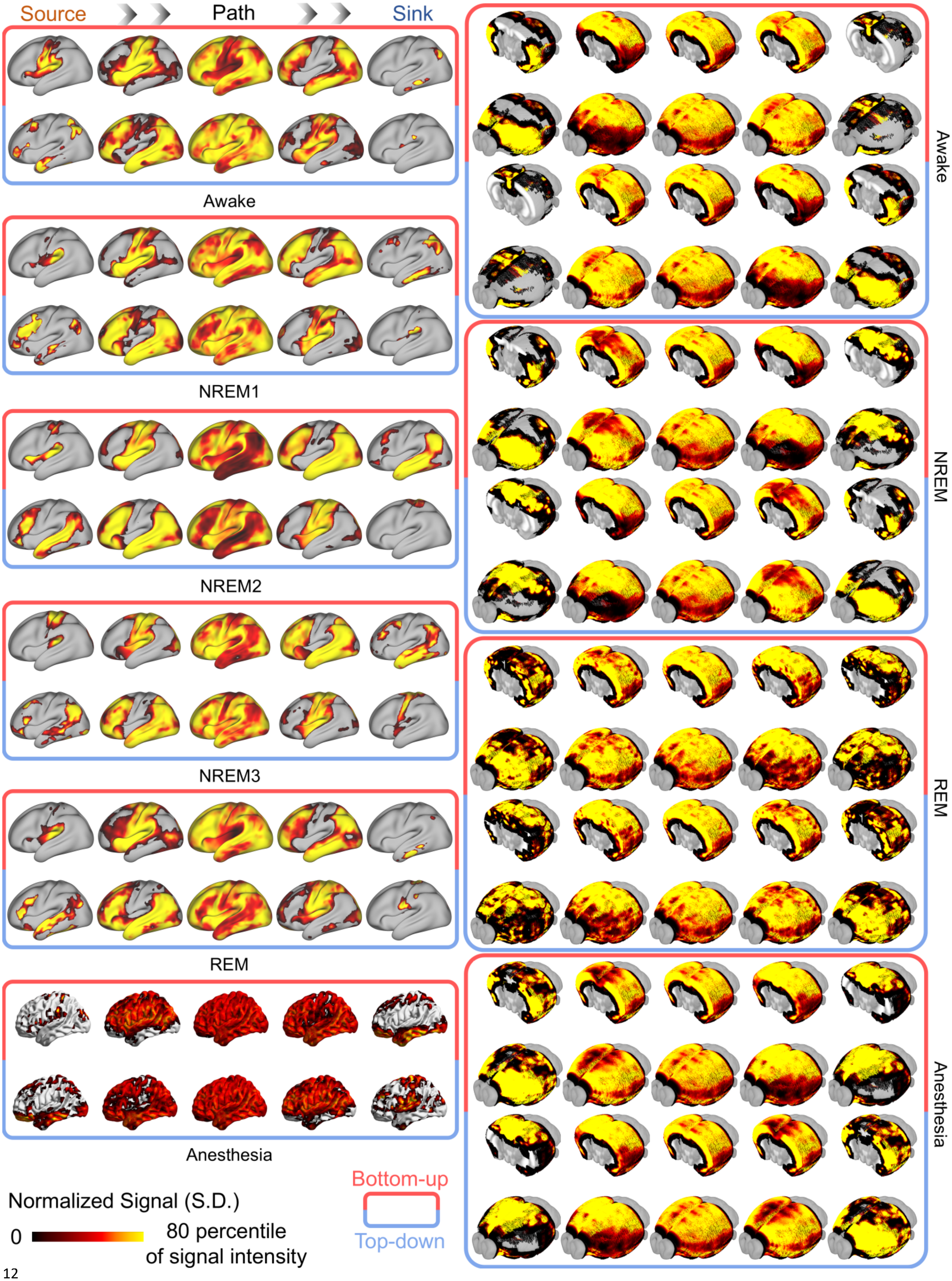

Source
Path
Sink
Awake
NREM1
NREM2
NREM3
REM
Anesthesia
Awake
NREM
REM
Anesthesia
Normalized Signal (S.D.)
0
80 percentile of signal intensity
Bottom-up
Top-down

**Fig. S9. Spatiotemporal patterns of multi-second waves across states of consciousness in humans and mice.** Spatiotemporal visualization of average normalized BOLD signal intensity during hierarchy-aligned multi-second wave events across states of consciousness in humans (left: wakefulness, NREM stages 1–3, REM sleep and propofol anesthesia) and mice (right: wakefulness, NREM sleep, REM sleep and dexmedetomidine anesthesia). For each state, the upper row (framed in red) illustrates bottom-up propagation and the lower row (framed in blue) illustrates top-down propagation. Image sequences show the temporal evolution of activity from negative time lags (left, earlier activation) to positive time lags (right, later activation) relative to the global signal peak (0 s). The color scale represents normalized BOLD signal intensity (standard deviations, SD), where bright yellow indicates high activity.

**Abbreviations:** BOLD, blood-oxygenation-level-dependent; NREM, non-rapid eye movement; REM, rapid eye movement.

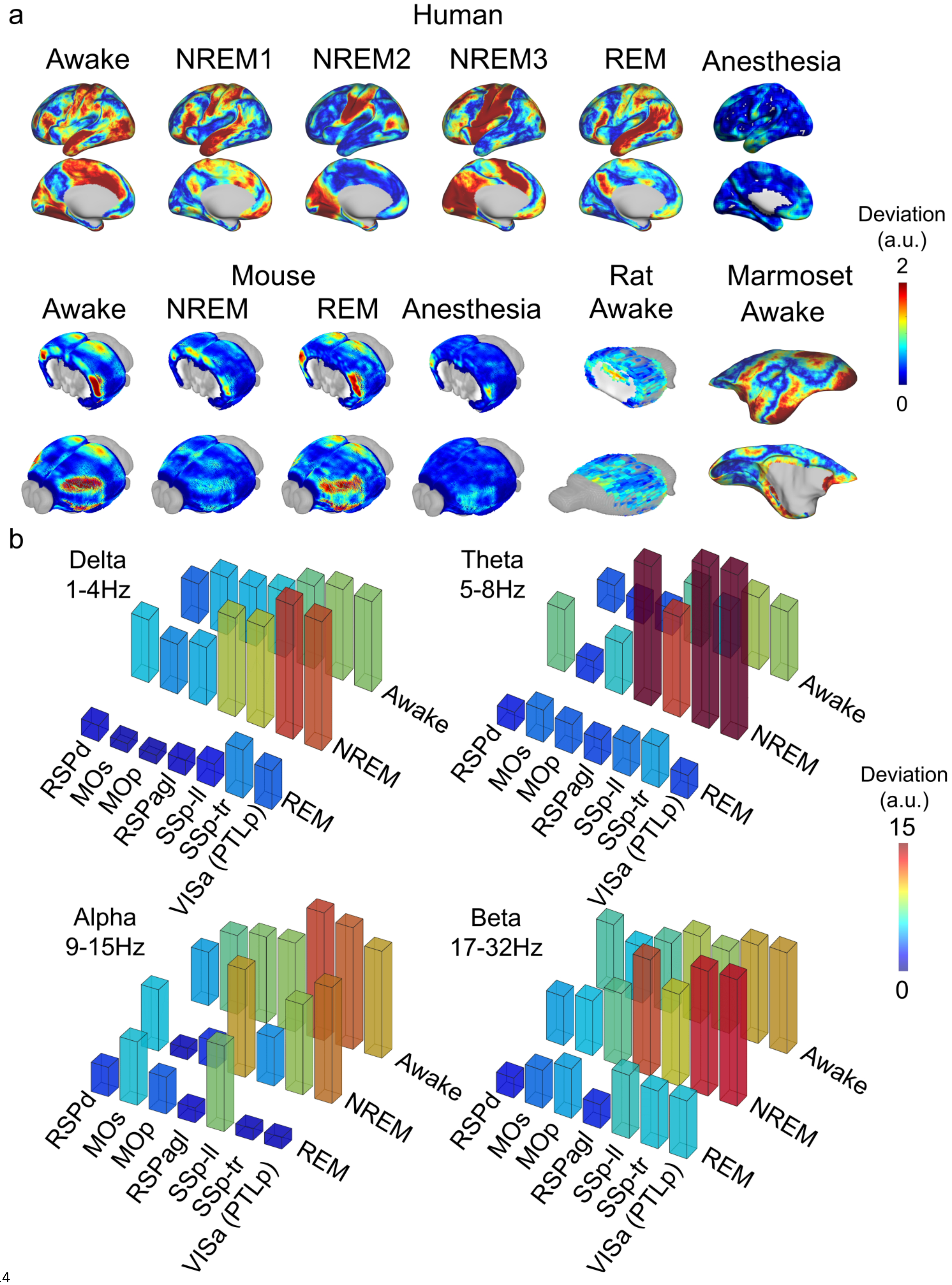

a
Human
Awake
NREM1
NREM2
NREM3
REM
Anesthesia
Deviation
(a.u.)
2
0
Mouse
Awake
NREM
REM
Anesthesia
Rat
Awake
Marmoset
Awake
b
Delta
1-4Hz
RSPd
MOs
MOp
RSPagl
SSp-ll
SSp-tr
VISa (PTLp)
Awake
NREM
REM
Theta
5-8Hz
RSPd
MOs
MOp
RSPagl
SSp-ll
SSp-tr
VISa (PTLp)
Awake
NREM
REM
Deviation
(a.u.)
15
0
Alpha
9-15Hz
RSPd
MOs
MOp
RSPagl
SSp-ll
SSp-tr
VISa (PTLp)
Awake
NREM
REM
Beta
17-32Hz
RSPd
MOs
MOp
RSPagl
SSp-ll
SSp-tr
VISa (PTLp)
Awake
NREM
REM

**Fig. S10. Cortical and frequency-specific deviations from the gradient–time-lag relationship. (a)** Deviation maps across species and states of consciousness. Cortical maps show the vertex- or voxel-wise absolute deviation of the principal propagation profile from the fitted principal functional connectivity gradient (PG) in humans (wakefulness, NREM1, NREM2, NREM3, REM and propofol anesthesia), mice (wakefulness, NREM, REM and dexmedetomidine anesthesia), rats (wakefulness) and marmosets (wakefulness). Warm colors indicate larger deviations (weaker local alignment between propagation timing and the PG), whereas cool colors indicate stronger alignment. Regions within the visual network, anterior cingulate cortex and parts of the somatomotor network consistently show large deviations across states. **(b)** Frequency-specific deviations from electrocorticography (ECoG) recordings in mice. Bar plots show deviation values (arbitrary units, a.u.) across cortical electrode sites for delta (1–4 Hz), theta (5–8 Hz), alpha (9–15 Hz) and beta (17–32 Hz) bands during wakefulness, NREM and REM sleep. Larger values indicate greater departures from the fitted relationship. Electrodes in the lateral agranular retrosplenial area (RSPagl), primary somatosensory trunk area (SSp-tr) and anterior visual/posterior parietal association area (VISa/PTLp) exhibit prominent deviations across frequency bands, particularly during NREM sleep.

**Abbreviations:** PG, principal functional connectivity gradient; NREM, non-rapid eye movement; REM, rapid eye movement; RSPd, dorsal retrosplenial area; MOs, secondary motor area; MOp, primary motor area; RSPagl, lateral agranular retrosplenial area; SSp-ll, lower limb region of the primary somatosensory area; SSp-tr, trunk region of the primary somatosensory area; VISa, anterior visual area; PTLp, posterior parietal association area.

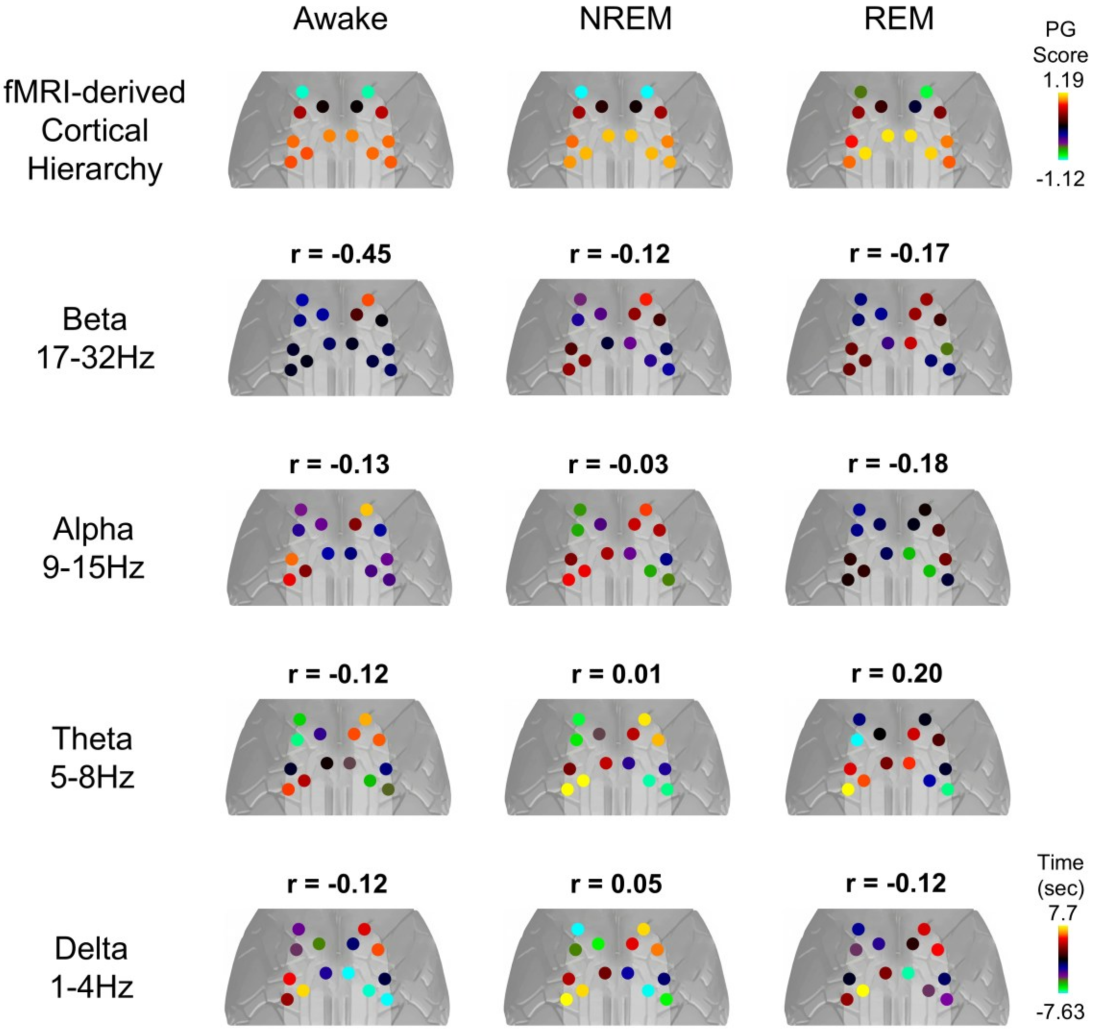


**Fig. S11. Comparison of the cortical hierarchy derived from fMRI and electrocorticography (ECoG) multi-second wave propagation profiles across lower frequency bands in mice.** Top row: fMRI-derived principal functional connectivity gradient (PG) projected onto ECoG electrode locations and averaged at the region-of-interest (ROI) level during wakefulness, NREM and REM sleep (color scale: PG values). Lower rows: ECoG band-power propagation profiles for beta (17–32 Hz), alpha (9–15 Hz), theta (5–8 Hz) and delta (1–4 Hz) bands, standardized and polarity-referenced to the somatomotor network as in the gamma-band analysis (Fig. 3e). Pearson’s correlation coefficients (r) quantify spatial similarity between each propagation profile and the fMRI-derived PG. In contrast to the gamma band (e.g., wakefulness $r = 0.54$), lower frequency bands exhibit weak or negative spatial correlations with the fMRI-derived PG across states. Color bars indicate relative time lags, where cool colors represent earlier relative activity and warm colors represent later relative activity.

**Abbreviations:** PG, principal functional connectivity gradient; ROI, region of interest; NREM, non-rapid eye movement; REM, rapid eye movement.

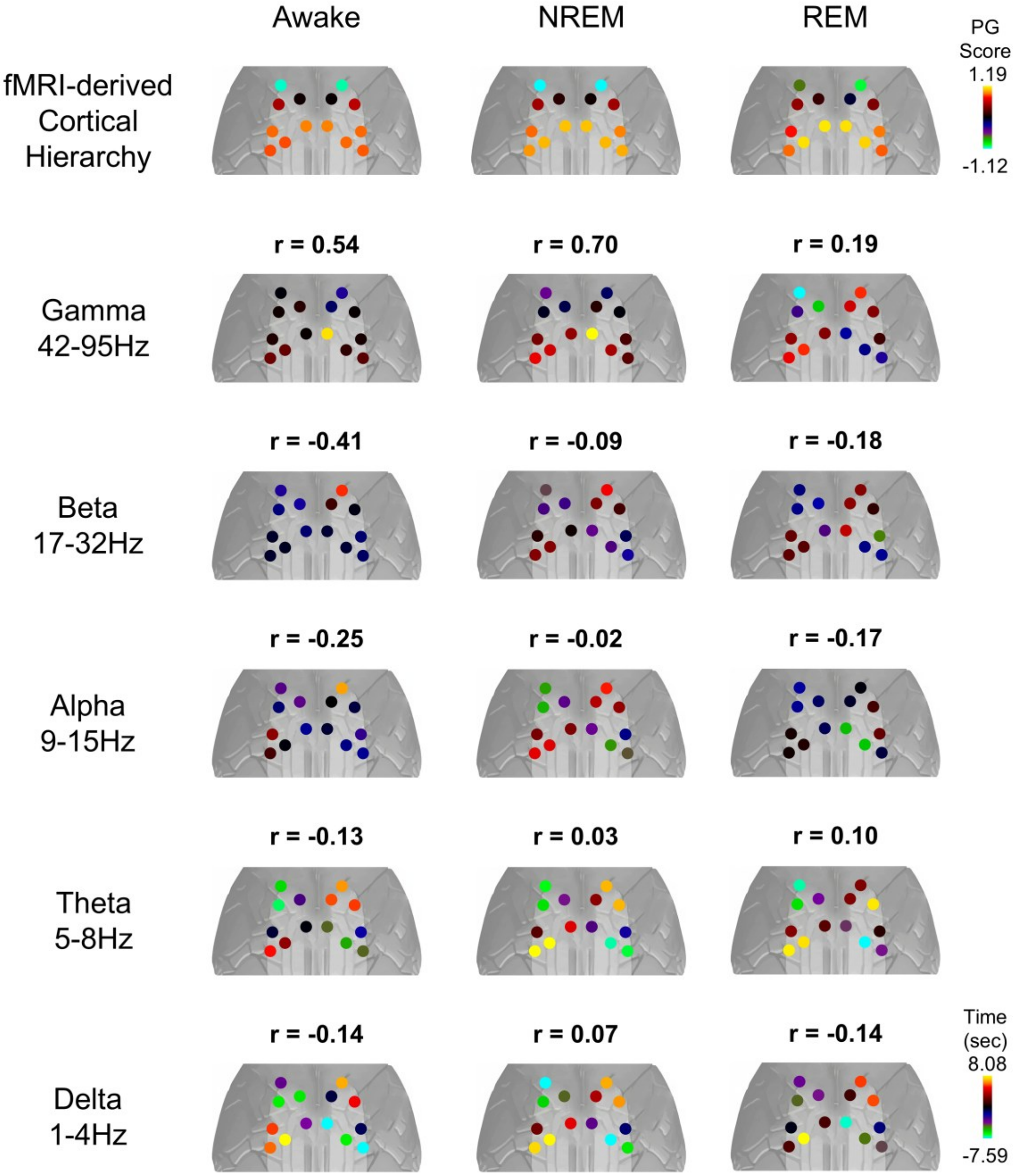



**Fig. S12. Mouse ECoG multi-second wave propagation profiles across frequency bands without channel interpolation.** Top row: fMRI-derived principal functional connectivity gradient (PG) projected onto ECoG electrode locations and averaged at the region-of-interest (ROI) level during wakefulness, NREM and REM sleep. Lower rows: ECoG band-power propagation profiles for gamma (42–95 Hz), beta (17–32 Hz), alpha (9–15 Hz), theta (5–8 Hz) and delta (1–4 Hz) bands. In this sensitivity analysis, channels containing missing values (“not a number,” NaN) during specific events were excluded rather than spatially interpolated. Gamma-band correlations (Pearson’s $r$) with the fMRI-derived PG were 0.54 during wakefulness, 0.70 during NREM and 0.19 during REM (compared with $r = 0.40$, $p = 0.157$ in the interpolated analysis, reflecting sensitivity to channel interpolation), whereas lower frequency bands (beta through delta) showed weak or negative correlations. Color scales indicate PG values and relative time lags (s), where cool colors represent earlier relative activation or lower PG values and warm colors represent later relative activation or higher PG values.

Abbreviations: PG, principal functional connectivity gradient; ROI, region of interest; NREM, non-rapid eye movement; REM, rapid eye movement; NaN, not a number.

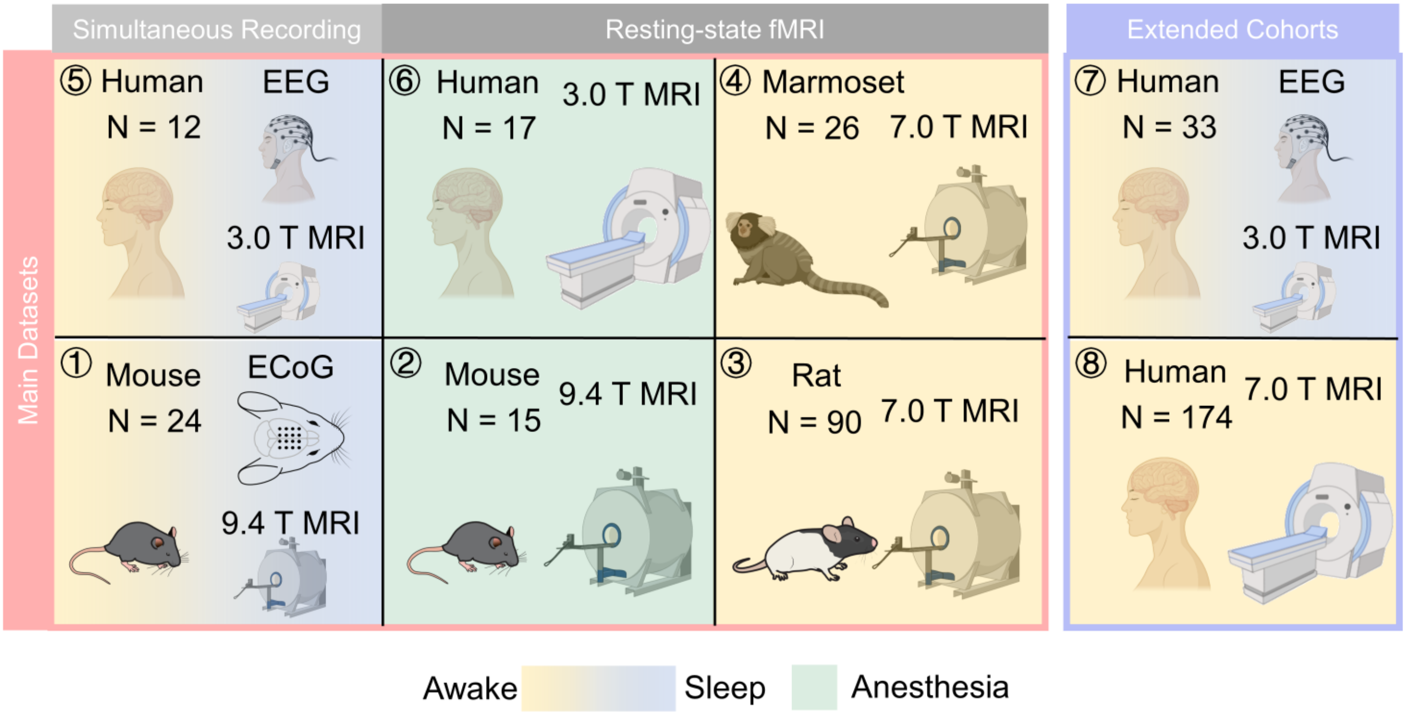



**Fig. S13. Overview of the multi-species and multimodal datasets.** The diagram is arranged in two rows and four columns. Primary datasets include human all-night sleep electroencephalography (EEG)–fMRI (3.0 T; 12 participants), mouse ECoG–fMRI (9.4 T; 24 mice, 46 sessions), human propofol anesthesia fMRI (3.0 T; 17 participants), NIH awake marmoset fMRI (7.0 T; 26 animals), mouse dexmedetomidine anesthesia fMRI (9.4 T; 15 animals) and awake rat fMRI (7.0 T; 90 animals). Additional human datasets comprise OpenNeuro ds003768 EEG–fMRI (3.0 T; 33 participants) and Human Connectome Project Young Adult (HCP-YA) 7.0 T fMRI (174 participants). The retained mouse natural-sleep fMRI analysis set contained 18 mice and 30 sessions (including both ECoG–fMRI and local field potential (LFP)–fMRI recordings), and the rat brain-volume–speed correlation used 63 animals. HCP-YA 7.0 T analyses included 174 participants (683 runs) in volume space and 173 participants (679 runs) in surface space. Source-cohort and analysis-specific sample sizes are detailed in the Methods and Table S1. Color coding indicates awake (yellow), wakefulness/sleep (yellow-to-blue gradient) and anesthesia (green) experiments. Created in BioRender. Ma, Z. (2026) https://BioRender.com/ouskdh8.

**Abbreviations:** HCP-YA, Human Connectome Project-Young Adult; LFP, local field potential.

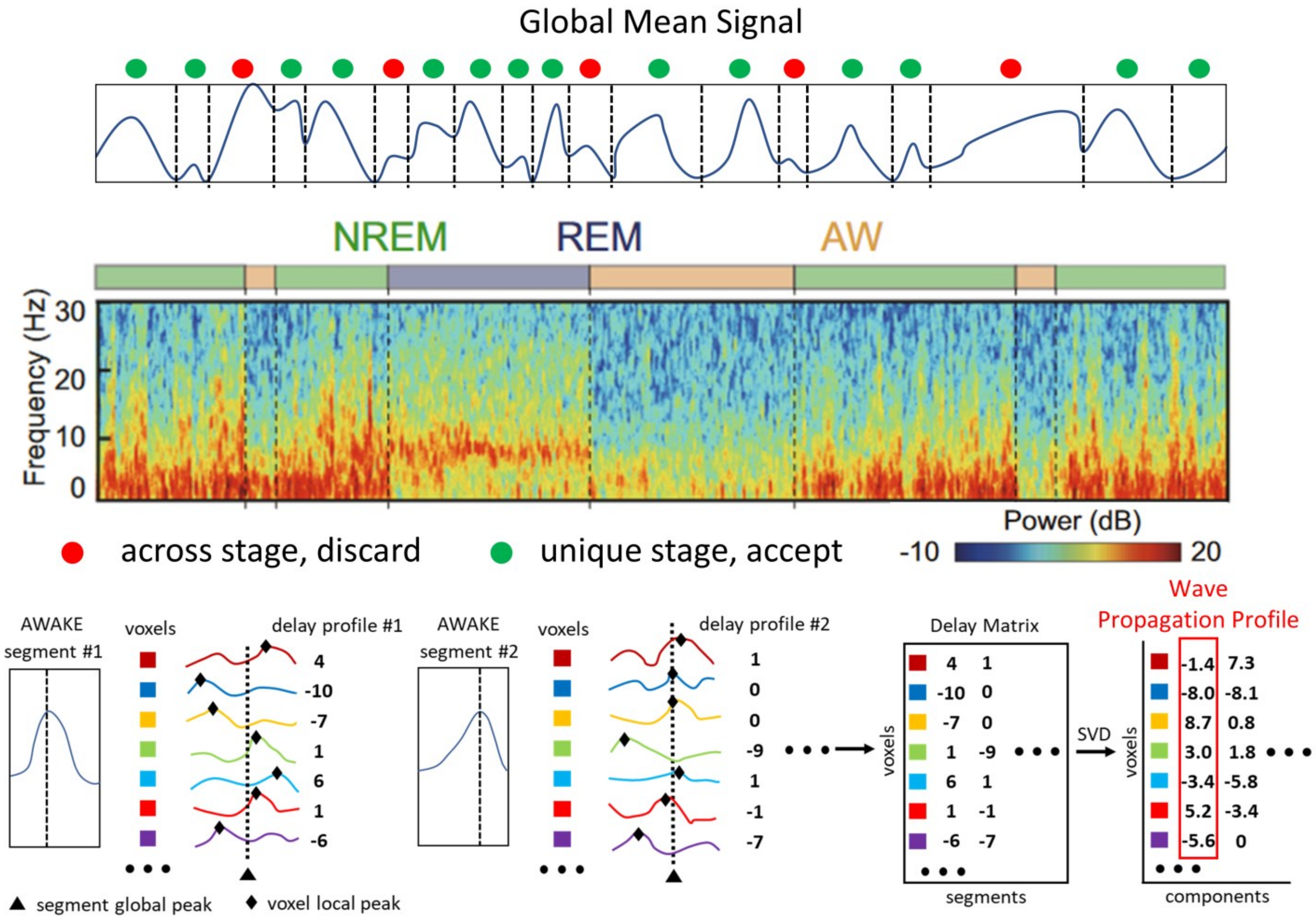


**Fig. S14. Technical workflow for multi-second wave principal propagation profile calculation.** Candidate events were defined between consecutive troughs of the global signal (restricted to positive global signal intervals). Within each candidate event, local signal-peak times were referenced to the global signal peak time to form an event-level time-lag map (selecting the largest-amplitude peak when multiple valid local peaks occurred). For segments confined to a single state of consciousness, the lag maps were concatenated into a state-specific delay matrix. Singular value decomposition (SVD) was applied to this matrix, and the first left singular vector was designated as the principal propagation profile.

**Abbreviations:** SVD, singular value decomposition; NREM, non-rapid eye movement; REM, rapid eye movement; AW, awake; dB, decibels.

**Table S1. Summary of datasets, sample selection, demographic characteristics and scan durations.** Species, states of consciousness, modalities, initial and final sample sizes, exclusions, sex and age are summarized across the eight datasets.

| Dataset | Species | State of consciousness | Modality | Initial n | Excl. n | Final sample | | | Age range | Number of runs (n) | TR (s) | fMRI volumes | Time (h) |
|---|---|---|---|---|---|---|---|---|---|---|---|---|---|
| | | | | | | **n** | **Sex** | | | | | | |
| | | | | | | | **M** | **F** | | | | | |
| Dataset 1: Mouse wakefulness and sleep resting-state ECoG–fMRI data | Mouse | Wakefulness; NREM; REM | ECoG/ LFP + fMRI | 24 | 6 | 18 | 18 | 0 | 8–10 weeks | 30 | 2 | 216,000 | 120.00 |
| Dataset 2: Resting-state fMRI data of dexmedetomidine-anesthetized mice | Mouse | DEX anesthesia | fMRI | 15 | 0 | 15 | 15 | 0 | 7–9 weeks | 15 | 1 | 9,000 | 2.50 |
| Dataset 3: Resting-state fMRI data of awake rats | Rat | Wakefulness | fMRI | 90 | 13 | 77 | 77 | 0 | Adult rats | 153 | 1 | 96,000 | 26.67 |
| Dataset 4: Resting-state fMRI data of awake marmosets (NIH cohort) | Marmoset | Wakefulness | fMRI | 26 | 0 | 26 | 19 | 7 | 1.88–9.00 years | 363 | 2 | 185,856 | 103.25 |
| Dataset 5: Human all-night sleep EEG-fMRI data (OpenNeuro Dataset ds005127) | Human | Wakefulness; N1, N2, N3; REM | EEG–fMRI | 16 | 4 | 12 | 4 | 8 | 20.8–33.1 years | 136 | 3 | 130,509 | 108.76 |
| Dataset 6: Resting-state fMRI data of humans during wakefulness and propofol-induced deep anesthesia (OpenNeuro Dataset ds003171) | Human | Wakefulness; propofol-induced deep anesthesia | fMRI | 17 | 0 | 17 | 13 | 4 | 18–40 years | 34 | 2 | 8,704 | 4.84 |
| Dataset 7: Human sleep resting-state EEG–fMRI data (OpenNeuro Dataset ds003768) | Human | Wakefulness; natural sleep | EEG–fMRI | 33 | 0 | 33 | 17 | 16 | 22.1 ± 3.2 years | 209 | 2.1 | 47,323 | 27.61 |
| Dataset 8: Human Connectome Project–Young Adult 7 T resting-state fMRI data (HCP-YA) | Human | Wakefulness | fMRI | 174 | 0 | 174 (vol.) | 68 | 106 | 22–36 years | 683 | 1 | 614,687 | 170.75 |
| | | | | | 1 | 173 (surf.) | 68 | 105 | | 679 | | 611,087 | 169.75 |
| **Total** | **—** | **—** | **—** | **395** | **23** | **372** | **231** | **141** | **—** | **1,623** | **—** | **1,308,079** | **564.36** |

**Abbreviations:** Excl., excluded; TR, repetition time; LFP, local field potential; NREM, non-rapid eye movement; REM, rapid eye movement; DEX, dexmedetomidine; HCP-YA, Human Connectome Project-Young Adult; vol., volume space; surf., surface space.
